# Cross-species axial trunk organoids reveal non-cell-autonomous regulation of developmental timing

**DOI:** 10.64898/2026.11.30.770183

**Authors:** Pranav S. Ramesh, Bethany M. Moore, Tarek H. Drissi, Margaret Rusteika, Ross E. B. Fitzsimmons, Rkia Dardari, Wendy Limlahapun, Jaime A. Neira, Cameron Semper, Alexander W. Lohman, Holly Sparks, Ron Stewart, Jeff A. Biernaskie, Li-Fang Chu

## Abstract

Axial trunk development proceeds according to a species-specific temporal program. While several cell-autonomous regulators of this program have been described, it remains unclear whether non-cell-autonomous cues can also influence developmental timing. Pluripotent stem cell (PSC)-derived models of trunk development, including somitoids and trunk-like structures (TLSs), provide powerful systems for addressing this question, given their ability to self-organize, break symmetry, and commit to gastrulating cell fates. However, substantial variation in signaling requirements and differentiation strategies across existing models limits cross-species generalizability and obscures the conserved signaling logic underlying trunk development. To decode this logic, we used a human *MEOX1* reporter to track somite fate commitment in real-time in a highly tractable somitoid model system. We identified opposing effects of FGF2 and WNT signaling on the spatiotemporal onset of somite fate commitment and defined a signaling balance that coordinates somite segmentation with axial elongation. This signaling logic reproducibly generated somitoids across seven independent human PSC lines and, following species-specific tuning of the same logic, enabled generation of the first porcine PSC-derived TLSs. Porcine organoids underwent symmetry breaking and trunk morphogenesis approximately twice as rapidly as their human counterparts, establishing a 3D *in vitro* platform that preserves developmental allochrony associated with somitogenesis. Leveraging this platform, we generated human-porcine chimeric trunk organoids and found that co-development with “faster” porcine neighbors significantly accelerated the onset of the human MEOX1*^+^* somite program independently of the human *HES7* segmentation clock timing. NOTCH signaling inhibition attenuated this acceleration, which was restored upon NOTCH over-activation in the surrounding porcine cells. Together, our work uncovers a previously unrecognized non-cell-autonomous mechanism regulating species-specific developmental timing and provides a cross-species platform for defining the conserved and species-adapted mechanisms governing early body axis formation.

**Graphical Abstract:** 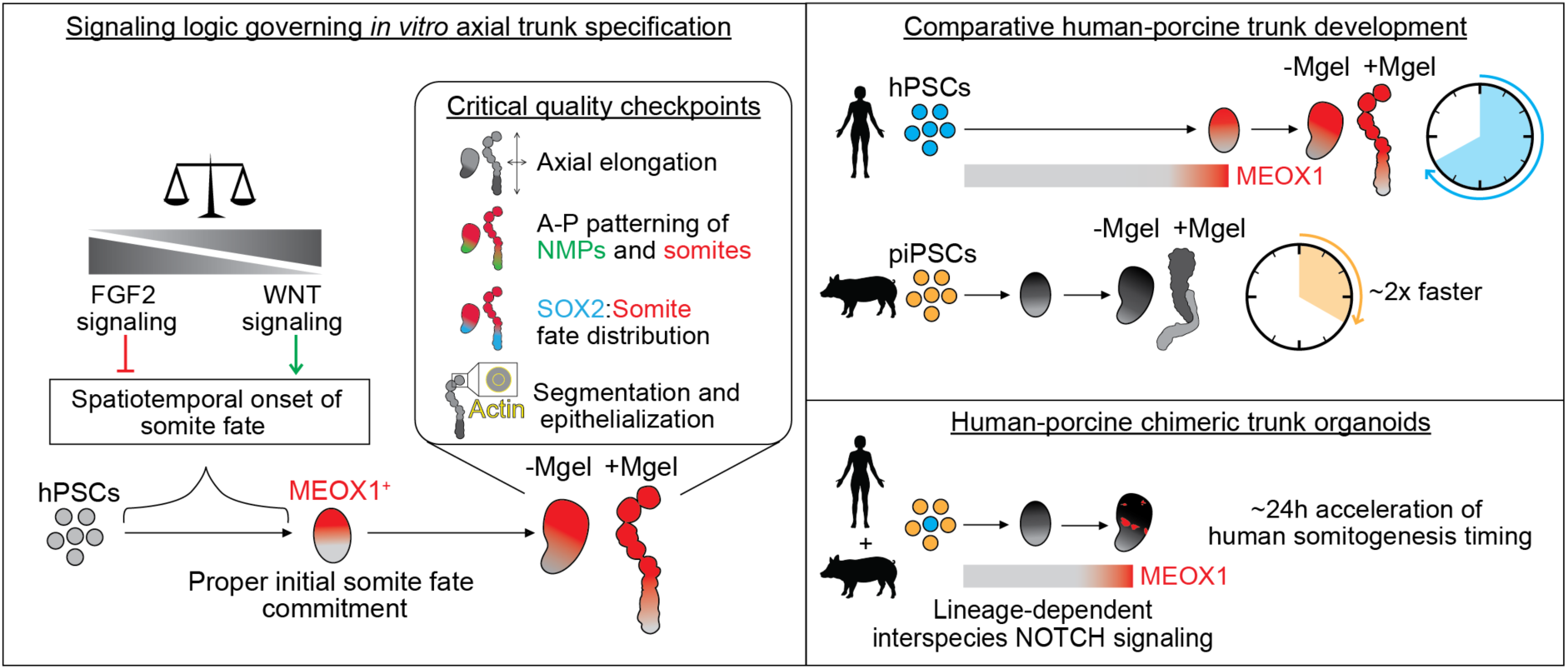

**Highlights:**

- An FGF2-WNT signaling balance governs human somitoid development *in vitro*
- Species-specific adjustment of this balance enables reproducible generation of porcine TLSs
- Human and porcine organoids preserve developmental allochrony associated with somitogenesis
- Human-porcine chimeric trunk organoids reveal a non-cell-autonomous regulation of species-specific developmental timing

## Introduction

Formation of the vertebrate trunk requires coordinated development of the axial skeleton and spinal cord. This process occurs as vertebral precursors called ‘somites’ are generated periodically (termed “somitogenesis”) from the presomitic mesoderm (PSM) tissue flanking the developing neural tube along the antero-posterior (A-P) axis of the embryo. The periodicity of somitogenesis is governed by a ‘segmentation clock’ that ensures timely PSM-to-somite differentiation ^1–3^. Co-development of the PSM and neural tube is regulated by bipotent progenitors residing in the posterior tail bud, called neuromesodermal progenitors (NMPs) ^4–8^. Precisely coordinated NMP-derived cell fate decisions allow for the continuous replenishment of axial tissues, aiding progressive somite segmentation and trunk elongation.

The FGF and WNT signaling pathways are especially critical for proper somite differentiation ^9–18^. *Brachyury (TBXT)-Cre-*driven loss of either *FGFR1* or *β-catenin* causes aberrant somite differentiation and a severely truncated axis ^10,12^, highlighting that precise coordination of both FGF and WNT signaling is essential for somite fate commitment. One of the earliest markers of this fate commitment is the transcription factor *mesenchyme homeobox 1* (*MEOX1*), which is expressed in the nascent somites as early as stage 6 in chick embryos ^19^ and E7.5 in mouse embryos, preceding visible segmentation ^20,21^. Therefore, we hypothesized that a proper spatiotemporal expression pattern of *MEOX1* defines successful fate commitment at the onset of somitogenesis and could be used to define a conserved FGF-WNT “signaling logic” that allows reproducible modeling of somitogenesis *in vitro*.

Pluripotent stem cells (PSCs), including embryonic stem cells (ESCs) and induced pluripotent stem cells (iPSCs), have enabled the generation of axial trunk organoids that provide tractable systems for studying cell-cell communication and tissue self-organization associated with somitogenesis ^22–35^. For example, human and mouse PSC-derived models including micropattern-organoids ^30^, somitoids ^22,36^, axioloids ^25^, segmentoids ^26^, and trunk-like structures (TLSs) ^27,28,37,38^ recapitulate critical features of gastrulation, including symmetry breaking, morphogen response ^39^, axial elongation, somitogenesis, and cross-lineage co-development. However, there exists considerable variation in the differentiation strategies used to generate these organoids, especially in the length and mode of differentiation (i.e., with or without pre-treatment before aggregation), and the strengths of exogenous FGF and WNT signaling pathway modulators used (**Table S1**). There is a lack of a defined signaling “logic” that governs successful generation of these organoids in a reproducible manner. Moreover, given the central role of these pathways during trunk development ^9–18^, this variation obscures the conserved signaling principles underlying somitogenesis. It also limits the development of a broadly applicable model with defined quality checkpoints that can accommodate PSC line-to-line variation within and across species to be able to study species-specific somitogenesis programs.

Somitogenesis proceeds with remarkably different tempos across species despite following highly conserved developmental programs, a phenomenon termed developmental allochrony ^40–46^. Recent studies have attributed these differences primarily to cell-intrinsic mechanisms, including protein stability and turnover ^44,47–49^, transcription and translation rates ^23,42,50^, and metabolic activity ^46,51–54^. However, given that cell-cell communication is a critical feature of embryonic development, whether developmental timing can also be influenced by non-cell-autonomous cues remains unknown.

Here, we first established a tractable hESC-derived somitoid model with defined quality-control checkpoints for axial development and somitogenesis. Using a human *MEOX1* reporter to track somite fate commitment in somitoids, we show that a balance of FGF2-WNT signaling defines a signaling logic coordinating nascent somite specification, segmentation, and axial elongation. This protocol reproducibly generated somitoids across two hESC and five hiPSC lines and, following species-specific adjustment, also enabled the generation of the first reported porcine TLSs. Porcine TLSs progressed on a faster developmental schedule, providing a 3D *in vitro* platform for studying developmental allochrony. We leveraged this platform to generate human-porcine chimeras, revealing previously unrecognized non-cell-autonomous regulation of developmental timing. Together, our work defines a conserved signaling principle governing somitogenesis, and provides a cross-species platform for dissecting the mechanisms that set developmental timing.

## Results

### Quality checkpoints defining robust generation of hESC-derived somitoids

*In vivo*, somite cells differentiate via a sequential progression through NMP and PSM cells along the A-P axis (**Figure 1A**). However, our initial efforts to generate human somitoids containing these cell types by strictly following protocols optimized for hiPSC lines ^22,25,26^ were largely unsuccessful when directly applied to H1 and H9 hESC lines. We reasoned that line-to-line variability, together with the absence of standardized developmental checkpoints, contributed to this inconsistency. We therefore adapted existing 3D protocols with two key modifications- 1) Initiating differentiation directly by 3D aggregation without the 2D pretreatment steps used in some published protocols (**Table S1**); and 2) Simultaneously titrating exogenous FGF2 (F) and CHIR99021 (CH) concentrations to identify an optimal balance between the two pathways that promotes robust somitic differentiation. We previously showed that a differentiation cocktail containing 100 nM LDN193189 (BMP antagonist), 2µM A83-01 (TGFβ antagonist), 100ng/mL FGF2, and 5µM CHIR99021 (hereafter “F100CH5”) robustly induced PSM-somite differentiation in H1 and H9 hESCs ^55,56^. Aggregating hESCs directly in F100CH5 for the first 48h, followed by serial exchange into the basal medium, resulted in robust symmetry breaking and axial elongation by 96 and 120h post-aggregation (**Figures 1B-D and 5A-C**).

**Figure 1:**
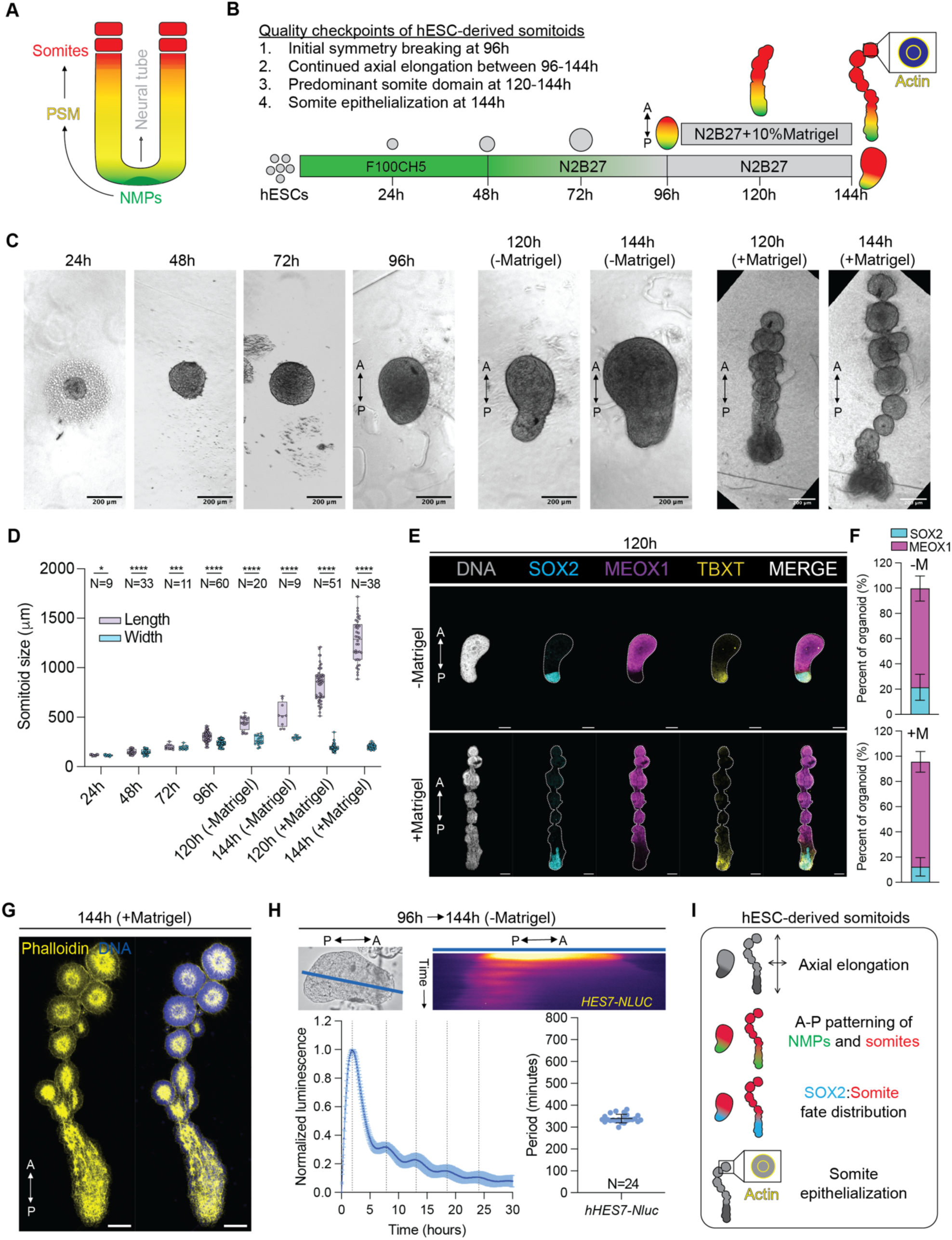
Quality checkpoints defining robust generation of hESC-derived somitoids. (A) Schematic illustrating the progression from neuromesodermal progenitors (NMPs) to the neural tissue or the presomitic mesoderm (PSM), the latter further giving rise to somitic tissue. (B) Schematic representation of the hESC somitoid differentiation protocol defining four quality checkpoints of a successful differentiation. (C) Representative brightfield images showing hESC somitoid development. (D) Morphometric measurements of the long (length) and short axes (width) of somitoids across timepoints. Statistical analysis performed using ratio paired t tests (*p<0.05; ***p<0.001; ****p < 0.0001). Data pooled from at least three independent differentiations. (E) Immunofluorescence of 120h somitoids showing anterior MEOX1 expression and a posterior TBXT⁺SOX2⁺ NMP population. Images shown are representative of >10 somitoids. (F) Quantification of SOX2⁺ and MEOX1⁺ areas in somitoids with or without Matrigel at 120h. Each dot represents an individual somitoid: +Matrigel, N=26;-Matrigel, N=22. Data shown is mean ± sd. Data pooled from somitoids generated using H1 and H1-HES7 reporter lines from at least three independent differentiations. (G) Phalloidin staining of 144h somitoids reveals epithelialized somite-like structures with apical-basal actin organization. (H) Bioluminescence imaging of the segmentation clock in somitoids generated from an H1-*HES7* reporter line. Each dot represents an individual somitoid. Data shown is mean ± sd. Data compiled from N=24 somitoids derived from at least three independent experiments. (I) Summary of the critical features/quality checkpoints of a successful somitoid differentiation. Scale bars = 100 μm unless otherwise indicated.

To further benchmark this differentiation, we defined four developmental quality checkpoints across this protocol that could define successful somitoid generation (**Figure 1B**). The first was timely symmetry breaking and initiation of axial elongation preceding somite segmentation. This occurred at approximately 96h post-aggregation, when initially spherical aggregates broke symmetry and began elongating along the prospective A-P axis (**Figure 1C**). Addition of 10% Matrigel at this stage promoted the emergence of a single column of morphologically condensed somites by 120-144h (**Figures 1C and S1A; Video S1**). In the absence of Matrigel, somitoids continued to grow and adopted a characteristic teardrop morphology (**Figure S1A; Video S2**). Quantification of the long and short axes over time revealed a second checkpoint: sustained axial elongation from 96 to 144h post-aggregation (**Figure 1D**).

The third checkpoint was a predominant anterior MEOX1⁺ somitic domain occupying approximately 80% of the somitoid area by 120h (**Figure 1E**). Notably, this proportion remained consistent with or without Matrigel supplementation (**Figure 1F**). The fourth and final checkpoint was the formation of condensed, epithelialized somite-like structures, reflecting the mesenchymal-to-epithelial transition that accompanies somitogenesis ^57^. Phalloidin staining revealed apical organization of the actin cytoskeleton within individual somites consistent with patterning observed *in vivo* ^57^ (**Figure 1G**).

In addition to these morphogenetic features, hESC-derived somitoids exhibited a robust segmentation clock, visualized by bioluminescence imaging of an endogenously tagged *HES7* reporter (**Figure 1H; Video S3**) ^24^. Quantifying *HES7* oscillations in 96-144h somitoids revealed a clock periodicity of 338.9 ± 19.0 minutes, matching closely with previously reported human *HES7* clock timing *in vitro* ^22,24–26,32,58^. Together, hESC-derived somitoids display critical features of trunk development and somitogenesis including symmetry breaking, axial elongation, proper A-P fate distribution, somite segmentation and maturation (**Figures 1I and 5A**).

### scRNA-seq captures the developmental trajectory of hESC-derived somitoids

We next characterized H1 and H9-derived somitoids by scRNA-seq across multiple stages of differentiation: 24h, 96h, 120h (−Matrigel), and 120h (+Matrigel) (**Figure 2A-B**). Cell clustering of 29,693 revealed canonical lineages within the gastrulating embryonic trunk, including Posterior PSM (pPSM)/NMPs, PSM, Anterior PSM (aPSM)/Early somite, Somite, and Late somite populations (**Figure 2C, Table S2**). Pseudotime analysis showed a clear differentiation trajectory matching closely with our temporally resolved clustering **(Figure S1B**). The 24h somitoids contained a majority (>85%) NMP population, confirmed by the strong co-expression of *SOX2, TBXT, and CDX2* in these cells (**Figures 2E-F and S1C**). Notably, we observed a shift in the cell type proportions as somitoids matured with a decrease in NMPs and a concomitant increase in PSM, aPSM, somite, and late somite cell types (**Figure 2D**). Analyzing the HOX code revealed an enrichment of many 3’ HOX genes (*HOXB3, B4, C4, and D3*) suggesting that hESC somitoids could reflect a cervical-thoracic axial position along the *in vivo* embryonic axis (**Figure S1D**).

**Figure 2:**
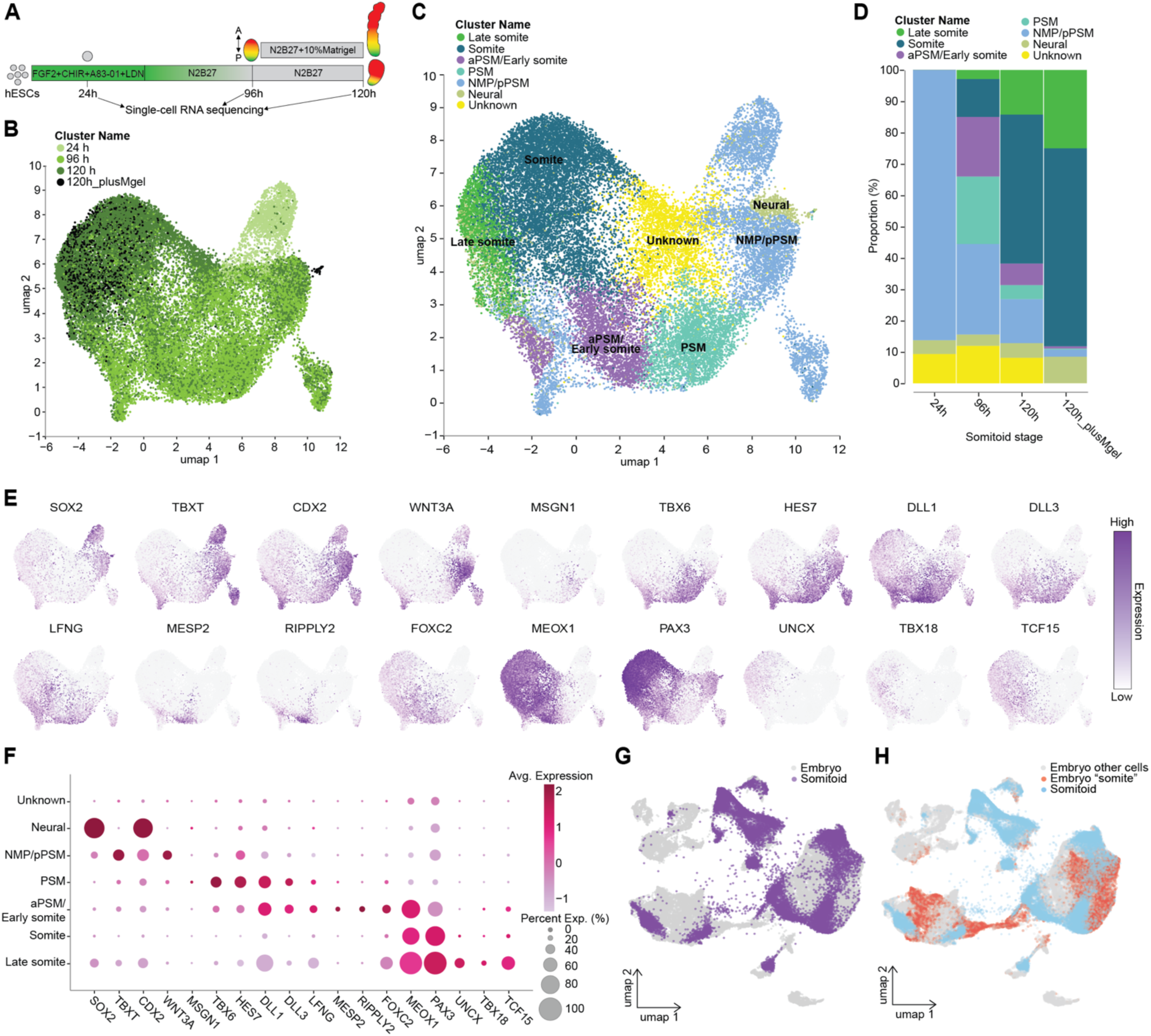
ScRNA-seq captures the developmental trajectory of hESC-derived somitoids. (A) Experimental design for single-cell RNA sequencing of somitoids generated from H1 and H9 hESCs. Aggregates were collected at 24h, 96h, 120h (-Matrigel), and 120h (+Matrigel). (B) UMAP visualization of cell clusters separated by developmental timepoint (N=2 lines, n=29,693). (C) UMAP visualization of cell clusters separated by cell-type annotation. (D) Proportion of cell types across somitoid developmental stages showing a progressive transition in cell fate proportions. (E) Feature plots showing proper expression pattern of canonical somitogenesis genes. (F) Dot plot showing expression of canonical somitogenesis markers across identified clusters. (G) Integration of the hESC somitoid scRNA-seq data with CS12-16 human embryo trunk dataset. (H) Annotation of embryo cell types within the integrated dataset reveals strong transcriptional similarity between somitoids and embryonic somitic lineage populations.

We further compared our somitoid dataset to published transcriptomic data from Carnegie stage (CS) 12-16 human embryonic trunks ^59^ (**Figure 2G**). Integrating the two datasets showed that our somitoids clustered closely to the cell types pertaining to the embryonic somitic lineage (NMPs, pPSM, aPSM, dermomyotome, sclerotome, syndetome, myotome, migrating hypaxial muscle, and chondrogenic progenitors) (**Figure 2H**). Pseudotime analysis performed separately on the embryo and somitoid samples within the integrated landscape revealed remarkably comparable transcriptional trajectories (**Figure S1E**). Furthermore, comparing our data with published axioloids ^25^ and segmentoids ^26^ revealed that the percentage of cells expressing critical markers of somitogenesis showed comparable transcriptomic distribution (**Figure S1F**).

Early mammalian development exhibits sex-specific differences in developmental pace, with female embryos showing a slight developmental delay ^60–63^. Interestingly, resolving our dataset by cell line revealed that H9 somitoids contained a higher proportion of NMP/PSM-associated progenitor populations and fewer differentiated somite cell types than H1 somitoids at 96 and 120h-post-aggregation (**Figure S2A**). Despite these compositional differences, gene expression of canonical somitogenesis markers and broader gastrulation-associated transcriptional programs were largely conserved between the two lines (**Figure S2B**). Consistent with the presence of more differentiated cell types, H1 somitoids showed an enrichment for GO terms associated with metabolic processes compared to H9, likely reflecting the sex-specific differences observed in developmental timing *in vivo* ^60–63^ (**Figures S2B and S2C; Table S3**).

Together, these data demonstrate that H1- and H9-derived somitoids recapitulate the major cellular states and transcriptional programs associated with human somitogenesis, and present as a reproducible model to study early somite fate commitment.

### An H1-*MEOX1* reporter cell line captures real-time somite fate commitment

While key morphological features of hESC-derived somitoids, including axial elongation and somite condensation, could be readily monitored, the onset and progression of somite fate specification could not be directly visualized in live organoids. We reasoned that a real-time somite fate reporter would allow us to qualitatively and quantitatively track this process and dissect how FGF and WNT signaling regulate the initiation and progression of the somite program (**Figure 3A**). To this end, we tagged the 3’ end of the endogenous *MEOX1* locus with a reporter cassette expressing *Nanoluciferase* (*NLuc*) and *tdTomato* using CRISPR-Cas9-mediated gene tagging in H1 hESCs (hereafter H1-*MEOX1*) (**Figure S3A-B**). H1-*MEOX1* showed robust tdTomato activation in a 2D somite differentiation protocol ^24,33^ confirming the specificity of the reporter (**Figure S3C**).

**Figure 3:**
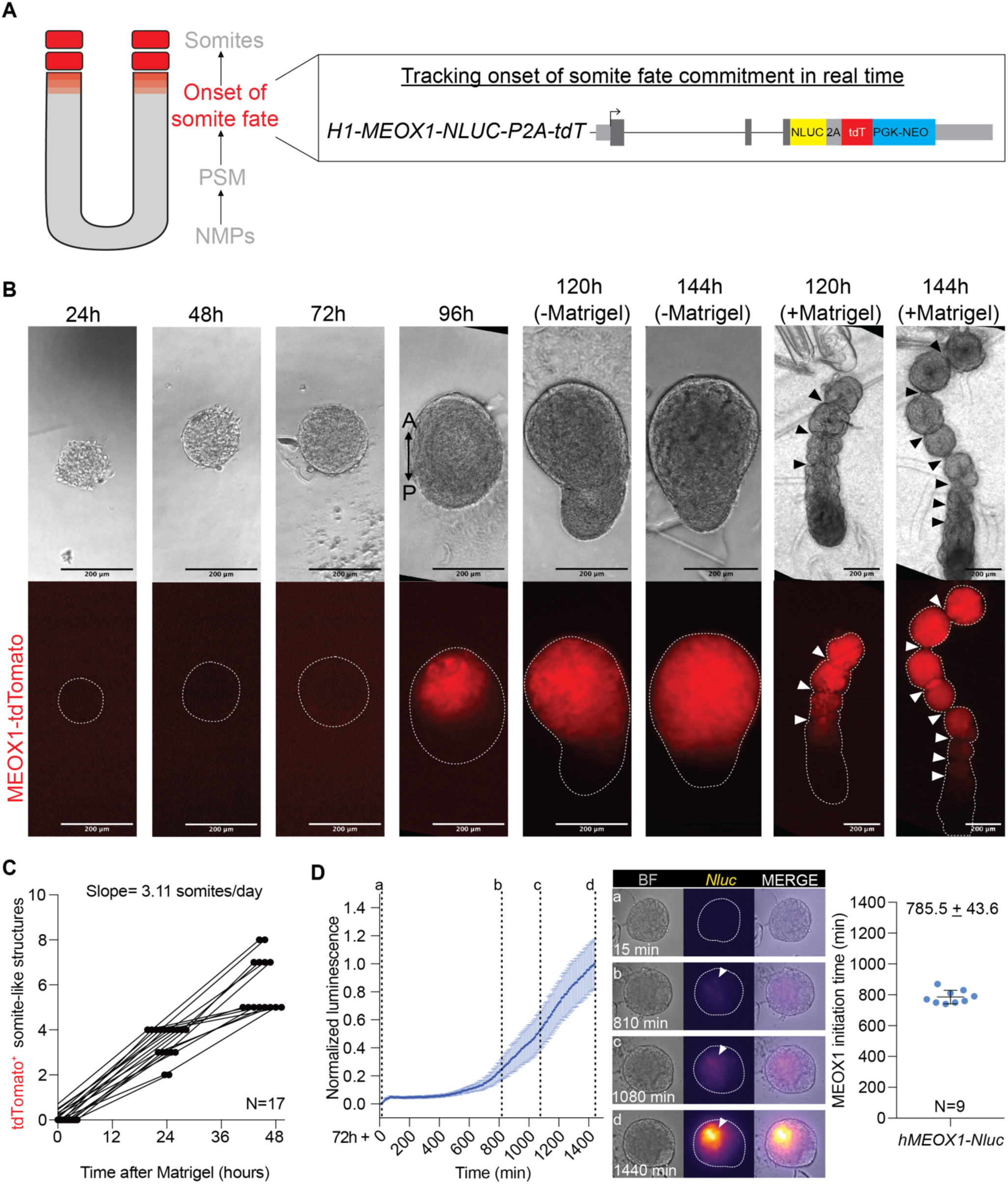
An H1-*MEOX1* reporter cell line captures real-time somite fate commitment. (A) Strategy for generating an endogenous human *MEOX1* reporter line in H1 hESCs. (B) Representative brightfield and MEOX1-tdTomato images during the course of hESC somitoid differentiation. MEOX1 expression is initiated *de novo* as somite-like structures develop in Matrigel-embedded somitoids (arrowheads). (C) Quantification of MEOX1⁺ somite-like structures formed following Matrigel embedding. Each dot represents an individual somitoid. Data compiled from N=17 somitoids compiled from at least three independent differentiations. (D) Bioluminescence imaging of MEOX1-NLuc showing activation of somite fate beginning at ∼84-86h post-aggregation. Each dot represents an individual somitoid. Data shown is mean ± sd. Data compiled from N=9 somitoids compiled from at least three independent differentiations. a-15 min, b-810 min, c-1080 min, d-1440 min relative to the 72h media-change timepoint. Scale bars= 200 μm

Upon generating H1-*MEOX1* somitoids, consistent with the initial symmetry breaking timepoint at 96h, we observed that the prospective anterior tip of the somitoid showed nascent MEOX1^+^ cells (**Figure 3B**, 96h). Notably, this activation of MEOX1 always occurred between 72-96h and was never detected earlier. Immunofluorescence analysis of 96h somitoids confirmed this anterior expression of MEOX1, while the posterior end co-expressed TBXT and SOX2 (**Figure S3D**). At 120h and 144h, somitoids showed progressive *de novo MEOX1* activation as new somite-like structures formed (**Figure 3B**). Quantifying the number of MEOX1^+^ somites formed over a 48h period and fitting a linear regression revealed a slope (somite formation rate) of 3.11 somites/day (**Figure 3C**), closely matching an estimated 3.4 somites/day rate previously reported in CS10-13 human embryos ^64^.

We next asked when exactly somite fate commitment initiated and sought to track this process in real time. Live-cell bioluminescence imaging revealed that MEOX1^+^ cells first emerged at approximately 84-86h post-aggregation (785.5 ± 43.6 minutes-post the 72h feed) (**Figure 3D**). The MEOX1^+^ signal further increased exponentially over the next 8-10 hours as more somite cells started to populate the anterior end of the somitoids (**Figure 3Da-d; Video S4**). We confirmed a complete overlap between endogenous MEOX1, reporter-derived NLuc, and tdTomato expression in 144h somitoids (**Figure S3E**), thereby enabling the use of tdTomato as a live proxy for *MEOX1* expression in all subsequent experiments. Together, our data establish the H1-*MEOX1* reporter as a faithful real-time readout of somite specification and show that the nascent somite cells first emerged approximately 3.5 days-post-aggregation in human somitoids.

### A precise balance of FGF and WNT signaling pathways is necessary to permit proper somitogenesis

Using the H1-*MEOX1* reporter, we sought to characterize the effects of tuning FGF and WNT signaling pathways on the onset of human somite specification in live somitoids (**Figure 4A**). We modulated the differentiation medium by only changing the FGF2 and WNT signaling strengths during the first 48h of aggregation, while keeping the rest of the protocol identical across conditions (**Figure 4B**). Combinatorial assays were designed to test four concentrations of CHIR99021: 3µM (CH3), 5µM (CH5), 7µM (CH7), and 9µM (CH9) with two concentrations of FGF2: 20ng/mL (F20) and 100ng/mL (F100), in a total of eight conditions. We quantified two key parameters at 96h post-aggregation: (1) the elongation ratio (Length/Width; values >1 indicate axially elongated somitoids) and (2) the percentage of the organoid area expressing MEOX1-tdTomato (Percent tdTomato^+^ population). We asked how this initial somite fate commitment correlated with axial elongation and subsequent somite segmentation (**Figure 4B**).

**Figure 4:**
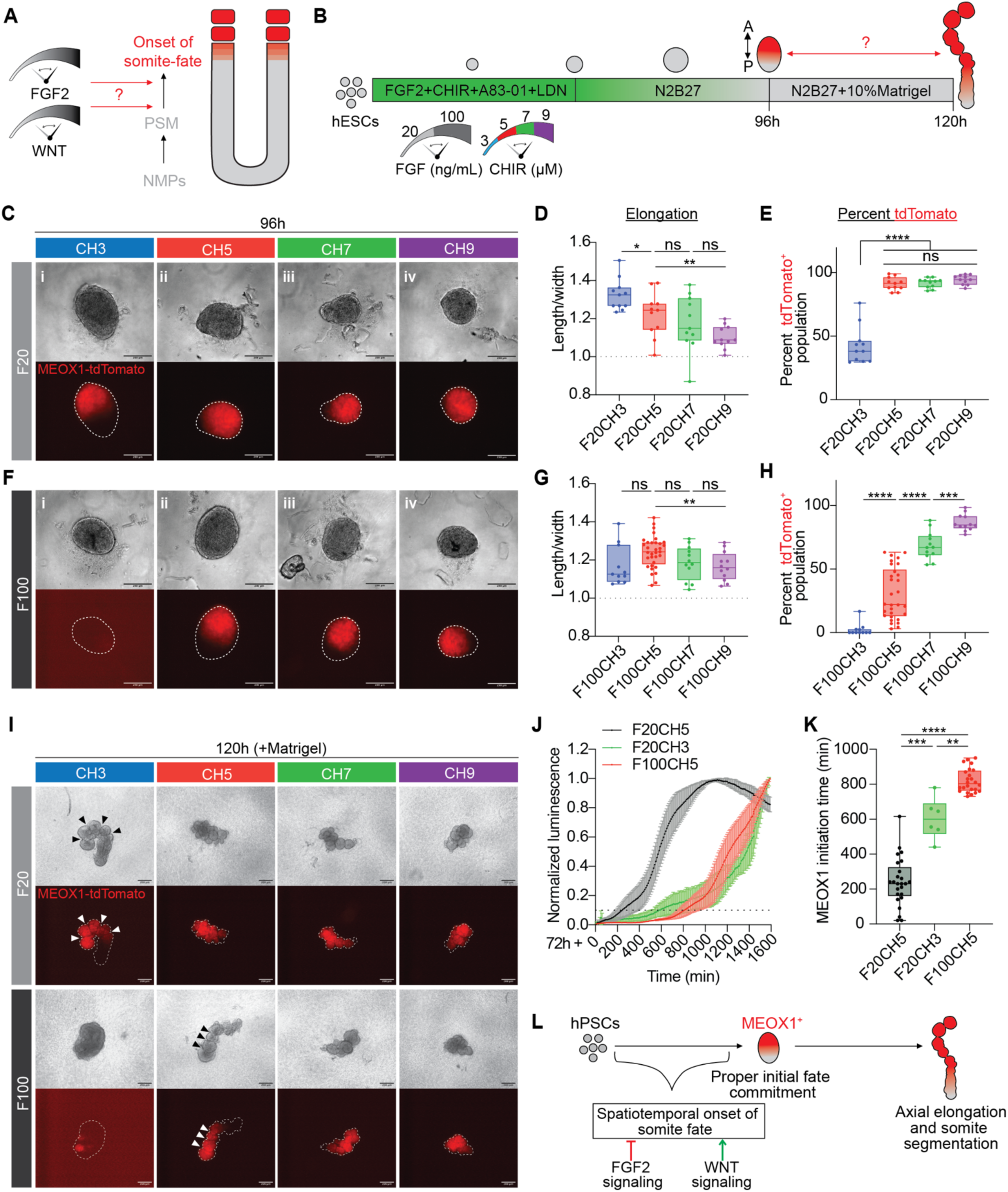
A precise balance of FGF and WNT signaling pathways is necessary to permit proper somitogenesis. (A) Schematic illustrating the unknown effects of systematic modulation of the FGF and WNT signaling on the onset of human somite fate commitment. (B) Experimental design for signaling perturbation during somitoid differentiation to assay for the effects of FGF2 and WNT signaling modulation. Somitoids were assayed for somite fate commitment at 96h and subsequent axial elongation and somite segmentation at 120h. (C) Representative brightfield and MEOX1-tdTomato reporter images of 96h somitoids generated under F20CH3 (i), F20CH5 (ii), F20CH7 (iii), and F20CH9 (iv). Images shown are representative of >10 organoids from at least three independent differentiations. (D) Quantification of axial elongation (length/width ratio) at 96h for signaling conditions shown in (C). Each dot represents an individual somitoid: F20CH3, N=11; F20CH5, N=11; F20CH7, N=10; F20CH9, N=11. Data points are pooled from at least three independent experiments. Statistical analysis performed using Welch’s unpaired t-test (ns, not significant; *p<0.05; **p < 0.01). (E) Quantification of percent MEOX1-tdTomato⁺ area at 96h for signaling conditions shown in (C). Each dot represents an individual somitoid: F20CH3, N=11; F20CH5, N=11; F20CH7, N=10; F20CH9, N=11. Data points are pooled from at least three independent experiments. Statistical analysis performed using Welch’s unpaired t-test (ns, not significant; ****p < 0.0001). (F) Representative brightfield and MEOX1-tdTomato images of 96h somitoids generated under F100CH3 (i), F100CH5 (ii), F100CH7 (iii), and F100CH9 (iv). Images shown are representative of >10 organoids from across three independent differentiations. (G) Quantification of axial elongation (length/width ratio) at 96h for signaling conditions shown in (F). Each dot represents an individual somitoid: F100CH3, N=11; F100CH5, N=33; F100CH7, N=12; F100CH9, N=12. Data points are pooled from at least three independent experiments. Statistical analysis performed using Welch’s unpaired t-test (ns, not significant; **p < 0.01). (H) Quantification of percent MEOX1-tdTomato⁺ area at 96h for signaling conditions shown in (F). Each dot represents an individual somitoid: F100CH3, N=11; F100CH5, N=33; F100CH7, N=12; F100CH9, N=12. Data points are pooled from at least three independent experiments. Statistical analysis performed Welch’s unpaired t-test (***p<0.001; ****p < 0.0001). (I) Representative images of Matrigel-embedded 120h somitoids. F20CH3 and F100CH5 conditions produce elongated structures with properly segmented somites (arrowheads). Images shown are representative of at least 10 organoids from across three independent differentiations. (J) Bioluminescence imaging of the *MEOX1-NLuc* reporter following the 72h media change under three different conditions-F20CH5, F20CH3, and F100CH5. Each activation curve is an average of 3-5 somitoids with the dark line showing the mean and the shaded region being the variation across individual somitoids. Data shown is representative of at least three independent differentiations. (K) Quantification of MEOX1 activation time obtained from the activation curve in (J). Each dot represents an individual somitoid: F20CH5, N=25; F20CH3, N=6; F100CH5, N=25. Statistical analysis performed using Welch’s unpaired t-test (**p < 0.01; ***p<0.001; ****p < 0.0001). Data pooled from at least three independent differentiations. (L) The proposed model where FGF2 signaling inhibits, and WNT signaling promotes, the spatiotemporal onset of somite fate commitment at 96h, which is a determinant of proper axial elongation and somite segmentation. Scale bars= 200 μm

Somitoids exposed to F20 broke axial symmetry most robustly at CH3 with a ratio of ∼1.3-1.5, with a subtle but significant decrease as the CH concentrations increased to 9µM (**Figures 4Ci-iv and 4D**). Interestingly, percent tdTomato^+^ area displayed more distinct differences, with all concentrations of CH above 3μM (F20CH5-9) showing >90% tdTomato expression, suggesting excessive somite fate commitment (**Figure 4E**). On the other hand, somitoids exposed to F100CH3 showed significant axial elongation but little-to-no tdTomato^+^ expression suggesting insufficient somite fate commitment (**Figure 4Fi and 4G-H**). As CH concentrations increased, the percent of tdTomato^+^ area once again increased and inversely correlated with axial elongation (**Figure 4Fii-iv and 4G-H**). Notably, for any given CH level, F20 somitoids always showed more somite fate commitment compared to F100 somitoids (for example, F20CH3 *vs*. F100CH3). Together, these data suggest that FGF2 signaling inhibits, while WNT signaling promotes, the spatial onset of somite fate commitment in a dose-dependent manner in human somitoids.

When supplemented with Matrigel at 96h, only two of these eight conditions favored proper somite segmentation between 120-144h: F20CH3 and F100CH5 (**Figure 4I**). At 96h, these were the only two signaling conditions that showed ∼30-50% organoid area marking tdTomato*^+^* somite fate commitment (F20CH3-42.7 ± 14.7; F100CH5-30.4 ± 20.1) (**Figure 4D-E and 4G-H**). Importantly, the trends observed at 96h were maintained at 120h in somitoids cultured without Matrigel, with F20CH3 and F100CH5 somitoids consistently showing comparable levels of axial elongation and tdTomato activation (**Figure S4A-B**). These data show that all FGF2-WNT balances except F100CH3 are “permissive” for human somite specification. However, robust axial elongation and somite segmentation require a precise level of early somite commitment, which was only observed under F20CH3 and F100CH5 conditions.

To access whether FGF2 and WNT signaling also regulated the temporal onset of MEOX1 between 72-96h post-aggregation, we performed real-time luminescence imaging of MEOX1-NLuc expression under three signaling conditions that enabled sequential perturbation of a single pathway at a time: F100CH5 *vs.* F20CH5 (effect of reducing FGF2) and F20CH5 *vs.* F20CH3 (effect of reducing WNT signaling) (**Figure 4J**). Our data revealed that, compared to the F100CH5 condition, MEOX1-NLuc expression initiated earlier by ∼350 minutes in F20CH3, and by ∼580 minutes in the F20CH5 condition (**Figure 4K, Video S5**). These data show that either reduced FGF2 signaling, or increased WNT signaling, resulted in an earlier initiation of MEOX1^+^ fate commitment in somitoids.

Finally, to characterize F20CH3 somitoids, we examined additional quality control checkpoints of trunk morphogenesis in addition to the timing of *MEOX1* activation (as described in **Figure 1**). 144h F20CH3 somitoids exhibited comparable A-P organization and fate distribution of MEOX1 expression, robust somite epithelialization and condensation, and sustained axial elongation (**Figure S4C-G**). Additionally, *HES7* bioluminescence imaging of F20CH3 somitoids revealed a robust segmentation clock with a comparable periodicity of 310.4 ± 15.6 minutes (**Figure S4H**). These data show that there exist at least two FGF2-WNT signaling balances that can permit robust H1 hESC somitoid development.

Our results propose a model where FGF2 inhibits, and WNT signaling promotes, the spatiotemporal onset of somite fate differentiation such that a precise balance of these two pathways is necessary to ensure a proper degree of initial somite commitment. This, in turn, is associated with proper somite segmentation and axial elongation in developing somitoids (**Figure 4L**).

### Reproducible generation of somitoids across independent hPSC lines

This signaling logic was reproducible and generalizable to make somitoids using H1 and H9 hESC lines ^65^ and five independent hiPSC lines tested (DF19-11 (DF19 hereafter) ^66^, 005B ^67^, SCTi003-A ^68^, UOCi005-A, and UOCi004-A ^69^) (**Table S4**). The resulting somitoids were assayed for all the quality checkpoints previously described: 1) Gross morphology at 120h/144h- Teardrop (-Matrigel) and somite segmentation (+Matrigel); 2) Proper A-P localization of somite cells; 3) Fate distribution of MEOX1^+^ *vs.* SOX2^+^ cells; 4) Somite epithelialization and condensation; and 5) Axial elongation (both -Matrigel and +Matrigel) (**Figure 5A**).

**Figure 5:**
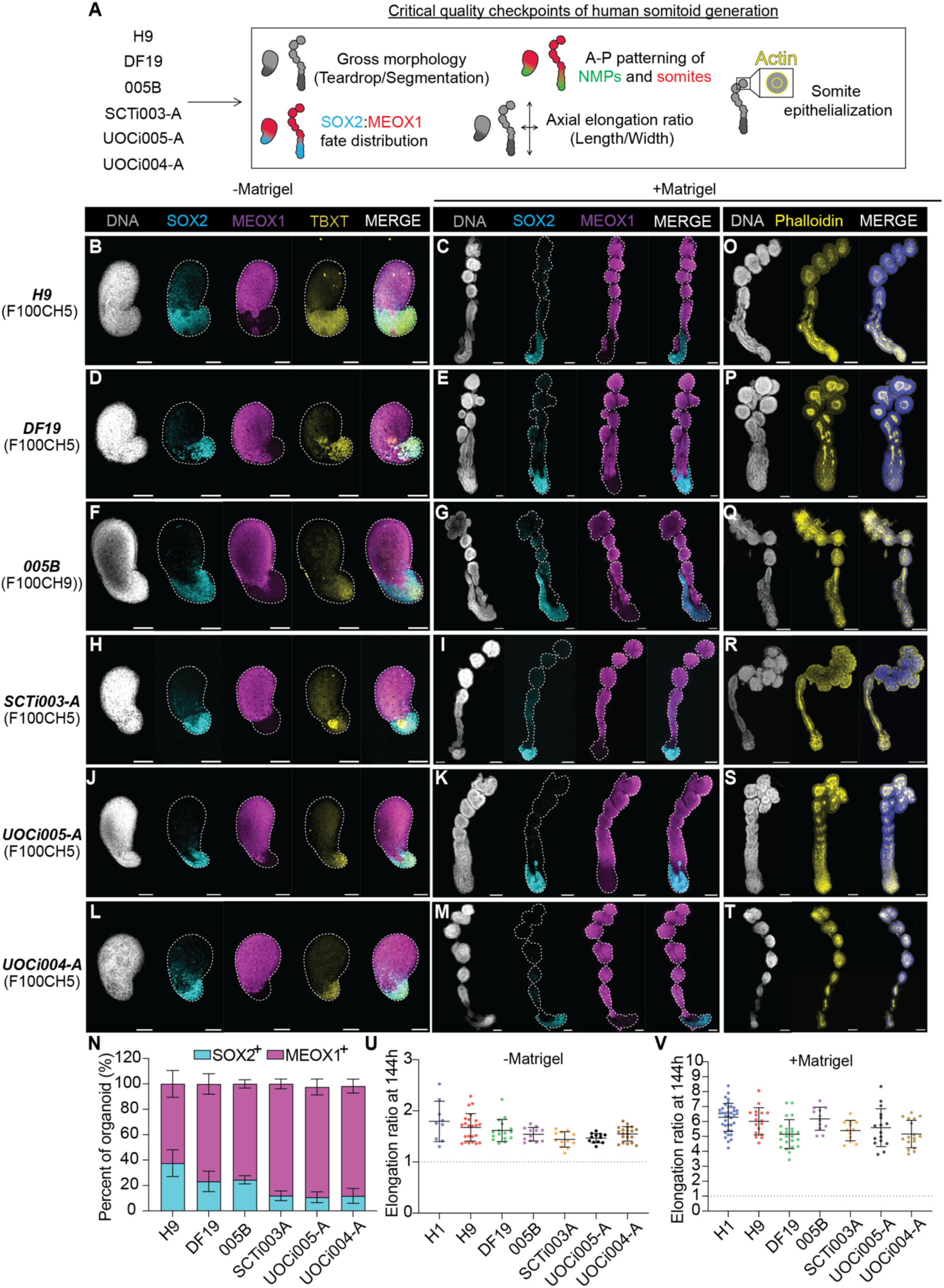
Reproducible generation of somitoids across independent hPSC lines. **(A)** Overview of the quality checkpoints used to assess successful somitoid formation across six independent hPSC lines (H9, DF19, 005B, SCTi003-A, UOCi005-A, and UOCi004-A). **(B-M)** Immunofluorescence analysis of 144h somitoids without Matrigel (**B, D, F, H, J, L**) and with Matrigel (**C, E, G, I, K, M**) across hPSC lines showing consistent A-P patterning. Images are representative of >10 somitoids from at least three independent differentiations. **(N)** Quantification of the proportion of SOX2⁺ and MEOX1⁺ areas across somitoids from each cell line. Each dot represents an individual somitoid. H9, N=21; DF19, N=15; 005B, N=11; SCTi003-A, N=7; UOCi005-A, N=15; UOCi004-A, N=23. Data shown is mean ± sd. Data from 120h +/- Matrigel and 144h +/-Matrigel somtioids derived from at least three independent differentiations were pooled. **(O-T)** Phalloidin staining of 144h somitoids (+Matrigel) from each cell line tested. Images are representative of at least 10 somitoids per cell line from at least two independent differentiations. **(U, V)** Quantification of axial elongation at 144h in somitoids cultured without (**U**) or with (**V**) Matrigel. Each dot represents an individual somitoid. -Matrigel: H1, N=9; H9, N=23; DF19, N=16; 005B, N=12; SCTi003-A, N=12; UOCi005-A, N=12; UOCi004-A, N=20. +Matrigel: H1, N=38; H9, N=17; DF19, N=19; 005B, N=12; SCTi003-A, N=12; UOCi005-A, N=17; UOCi004-A, N=17. Data shown is mean ± sd. Data pooled from at least three independent differentiations. Scale bars= 100 μm

Using the F100CH5 cocktail previously optimized for H1, we observed consistent teardrop morphology and somite segmentation in somitoids derived from H9, DF19, SCTi003-A, UOCi005-A, and UOCi004-A (**Figure S5A-E**). However, under the same signaling conditions, 005B-derived aggregates failed to axially elongate and showed a majority SOX2^+^ population without visible somite segmentation (**Figure S5F**). Simply fine-tuning the signaling balance to F100CH9 resulted in proper somitoid morphology using this line (**Figure S5G**).

Following this signaling optimization, all somitoids showed correct A-P patterning with MEOX1^+^ somite cells and SOX2^+^ TBXT^+^ progenitors populating the anterior and posterior ends, respectively (H9, **Figure 5B-C**; DF19, **Figure 5D-E**; 005B, **Figure 5F-G**; SCTi003-A, **Figure 5H-I**; UOCi005-A, **Figure 5J-K**; UOCi004-A, **Figure 5L-M**). Quantifying the fate distribution of MEOX1^+^ *vs*. SOX2^+^ cells showed some line-to-line variation; however, all the lines showed a predominant somitic identity with >50% MEOX1^+^ area (**Figure 5N**). 144h (+Matrigel) somitoids from all cell lines showed somite epithelialization with an apical-basal polarity of the actin cytoskeleton (H9, **Figure 5O**; DF19, **Figure 5P**; 005B, **Figure 5Q**; SCTi003-A, **Figure 5R**; UOCi005-A, **Figure 5S**; UOCi004-A, **Figure 5T**). Finally, all cell lines showed comparable axial elongation at 144h without (**Figure 5U**) and with Matrigel supplementation (**Figure 5V**). Collectively, these data show that we are able to generalize our protocol to reproducibly generate somitoids across multiple hPSC lines.

### Species-specific optimization of the FGF-WNT signaling balance enables generation of porcine TLSs

Next, we asked whether this FGF2-WNT signaling logic was conserved across species and would therefore enable the generation of axial trunk organoids using a porcine iPSC line previously established in the lab (piPSC8) ^55^. We first performed an identical FGF2-WNT signaling combinatorial titration experiment using piPSC-derived aggregates (**Figure S6A**). We assayed for the area of organoids expressing SOX2 *vs.* a somite marker PAX3 at 72h post-aggregation to determine the extent of somite fate commitment. In contrast to human somitoids, porcine aggregates exposed to F100 showed no detectable PAX3 or TBXT expression at any CH concentrations (**Figure S6B-C**, F100CH3-9). Therefore, according to our logic (**Figure 4L**), we hypothesized that a reduced FGF2 signaling strength may be necessary to permit the mesodermal/somite fate specification in this species. F20CH3, a condition that permitted hESC somitoid development, also did not show any PAX3^+^ somite cells (**Figure S6B-C**, F20CH3). However, increasing WNT signaling strength to CH5 or CH7 robustly induced both PAX3 and TBXT expression, establishing an anterior PAX3^+^ domain and a posterior SOX2^+^ and TBXT^+^ progenitor domain reminiscent of human somitoids (**Figure S6B-C**, F20CH5 and F20CH7). We chose the F20CH5 signaling balance for all subsequent experiments, as we observed inconsistent symmetry breaking with under F20CH7 (data not shown), likely due to the relatively larger proportion of PAX3^+^ somite compartment (**Figure S6B-C**, F20CH7).

Adapting this porcine-specific signaling balance to our human somitoid protocol resulted in porcine aggregates that routinely broke symmetry at 48h post-aggregation, twice as fast compared to human counterparts (**Figure 6A-B**). To adjust for this temporal difference, we used the first symmetry breaking timepoint as a cue for Matrigel supplementation, as we did with human somitoids. Remarkably, this time-adjusted near-identical protocol produced porcine TLSs with the co-development of a smooth neural tube-like structure alongside an epithelialized somite compartment as the organoid further elongated along the A-P axis at 72h and 96h post-aggregation (**Figure 6B-C and S6D**; **Video S6**). Without Matrigel, similar to human somitoids, porcine TLSs elongate into a teardrop morphology (**Figure S6D**, -Matrigel).

**Figure 6:**
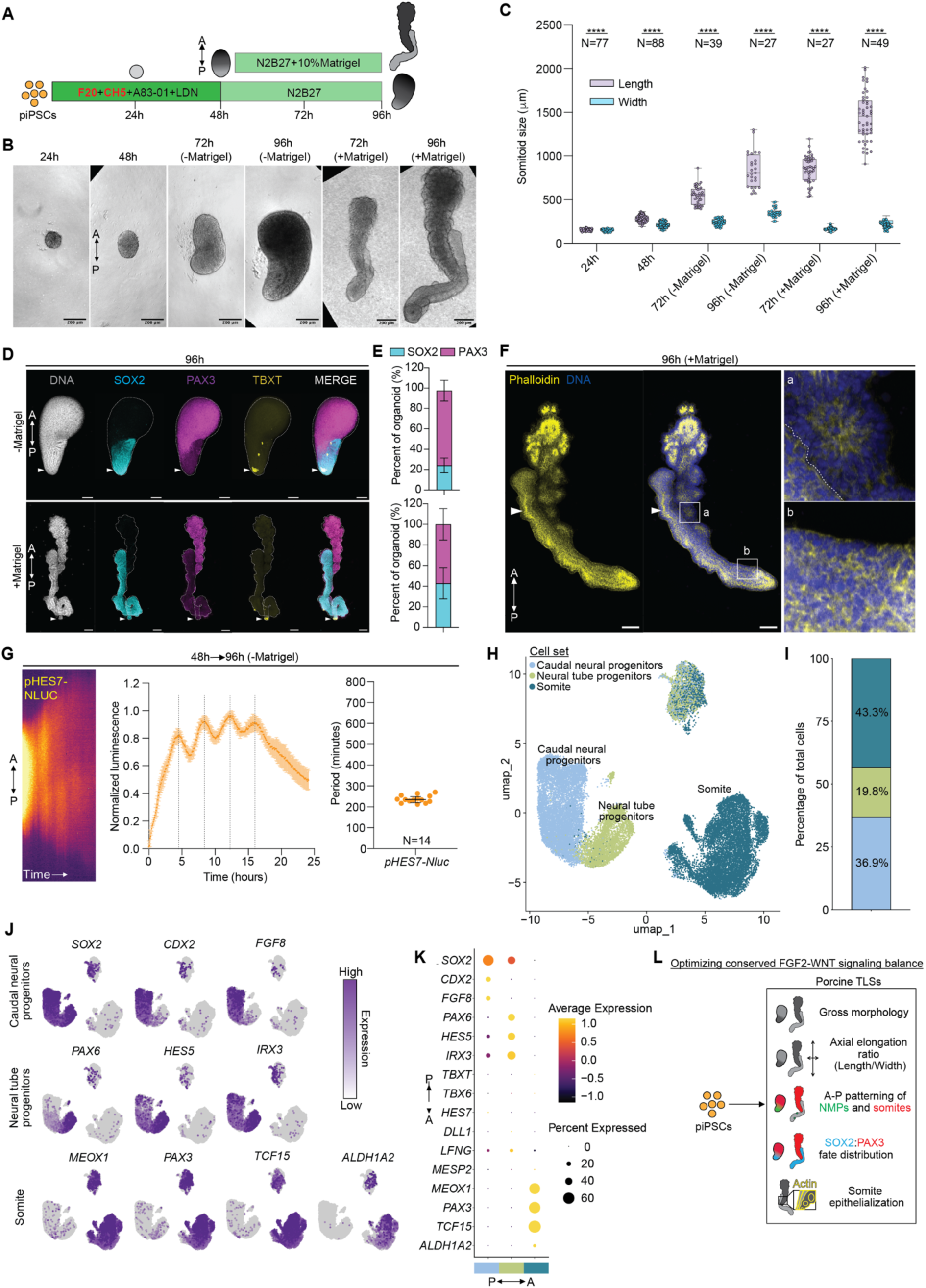
Species-specific optimization of the FGF-WNT signaling balance enables generation of porcine TLSs. (A) Schematic representation of the porcine TLS differentiation protocol. (B) Representative brightfield images of porcine TLS development. Images are representative of >10 independent TLS differentiations. (C) Morphometric measurements of the long (length) and short (width) axes of porcine TLSs across timepoints showing progressive axial elongation. Statistical analysis performed using ratio paired t-tests (****p < 0.0001). Data pooled from at least three independent differentiations. (D) Immunofluorescence of 96h porcine TLSs showing anterior PAX3 expression and a posterior TBXT⁺SOX2⁺ neuromesodermal progenitor (NMP) population, demonstrating proper A-P patterning. Images are representative of >10 independent TLSs. (E) Quantification of SOX2⁺ and PAX3⁺ areas in 96h porcine TLSs cultured with or without Matrigel (-Matrigel, N=20; +Matrigel, N=37). Data shown is mean ± sd. Data pooled from at least three independent differentiations. (F) Phalloidin staining of 96h porcine TLSs reveals an epithelialized somite (a) and neural tube compartment (arrowhead) whereas the posterior end of the TLS remains mesenchymal (b). Images are representative of >10 TLSs from at least three independent differentiations. (G) Bioluminescence imaging of the segmentation clock in 48-96h TLSs generated from a *pHES7-NLuc* reporter line. Each dot represents an individual TLS (N=14). Data shown is mean ± sd. Data pooled from two independent differentiations. (H) UMAP visualization of cell clusters separated by cell-type annotation in 96h porcine TLSs (N=1 line, n=26,167; Somite: n=11,335; Neural tube progenitors: n=5184; Caudal neural progenitors: n=9,648). (I) Frequency plot depicting the proportion of the different cell-type clusters. (J) Feature plots of canonical lineage markers for each cell type cluster. (K) Dot plot showing the expression of canonical somitogenesis markers across the identified cell-type clusters. (L) Summary of the optimized species-specific signaling framework to generate porcine TLSs under near-identical protocols to human somitoids. Scale bars = 100 μm unless otherwise indicated.

Immunostaining of 96h porcine TLSs showed spatially separated SOX2^+^ and PAX3^+^ domains, although we noticed very little expression of TBXT retained at this timepoint, with a concomitant expansion of a SOX2^+^-only domain developing alongside the somitic compartment (**Figure 6D**). Without Matrigel, we observed 73.4 ± 10.2% of the TLS area positive for PAX3 whereas with Matrigel supplementation, this percentage was 57.1 ± 15.1% (**Figure 6E**). Both the SOX2^+^ neural tube-like domain (**Figure 6F**, arrowhead) and the PAX3^+^ somite compartment (**Figure 6Fa**) displayed epithelialization in the anterior end of the organoid, but the posterior end of the TLS remained mesenchymal (**Figure 6Fb**). Notably, unlike human somitoids, this epithelialized somite compartment was not consistently associated with a column of visibly condensed somite blocks (**Figure S6D)**. Nevertheless, bioluminescence imaging of TLSs derived from a porcine *HES7*-reporter line ^55^ showed a robust segmentation clock with an average porcine-specific periodicity of 234.9 ± 14.9 minutes between 48-96h post-aggregation (**Figure 6G**). This periodicity is ∼1.4-fold lower compared to human somitoids, consistent with previously reported allochronic differences in human *vs.* porcine 2D segmentation clock models ^55^.

We benchmarked 96h porcine TLSs using scRNA-seq of 26,167 cells and identified three major trunk-associated populations comprising somitic cells (43.3%), neural tube progenitors (19.8%), and caudal neural progenitors (36.9%), consistent with co-developing somitic and neural tissues in porcine TLSs (**Figures 6H-I**). Somitic cells were enriched for canonical markers including *MEOX1, PAX3, TCF15*, and *ALDH1A2*, whereas neural tube progenitors expressed *SOX2, PAX6, HES5*, and *IRX3*. In contrast, caudal neural progenitors were characterized by *SOX2, CDX2*, and *FGF8* expression, consistent with a posterior neural progenitor identity (**Figures 6J** and **6K**). At this timepoint, *TBXT* and PSM-associated *TBX6* expression were largely absent with no clear enrichment in any cell population (**Figure S6E**). These data indicate that by 96h, residual caudal progenitors had largely transitioned away from a bipotent NMP-like state toward a more neural progenitor identity. PSM cells had progressed into a more mature somitic tissue, with a subset of the neural lineage further differentiating into a neural tube-like progenitor state. Consistent with these distinct axial identities, HOX expression displayed collinear organization, particularly across the *HOXA* and *HOXC* clusters, with somitic cells preferentially expressing more 3′ HOX genes and caudal progenitor cells enriched for the more 5′ HOX genes (**Figures S6F-G**).

We extended this protocol by fine-tuning the signaling balance to account for line-to-line variation and reproducibly generated TLSs using two additional piPSC lines- piPSC8-*HES7* reporter line (F20CH7, **Figure S6H**); and an independent parental line- piPSC10.5 (F20CH9, **Figure S6I**). TLSs generated from these lines showed comparable gross morphologies, SOX2-PAX3 fate distributions, cellular epithelialization, and axial elongation without (**Figure S6J**) or with (**Figure S6K**) Matrigel supplementation.

Together, these data demonstrate that the signaling logic governing somitogenesis in human somitoids is conserved across species and can be used to generate axial trunk organoids with a predominant somitic compartment (**Figure 6L**). Despite the conserved developmental programs, a striking difference between human and porcine organoids lies in their developmental timing. Porcine organoids broke symmetry by 48h and acquired a teardrop morphology with an anterior-patterned somitic compartment by 72h, approximately twice as rapidly as human somitoids, which reached these milestones at 96h and 120h, respectively (**Figures 1C, 6C, and 7A**). This pronounced difference in self-organizing behavior suggests that our system provides a powerful 3D platform for investigating developmental allochrony during trunk morphogenesis (**Figure 7B**). Leveraging this platform, we next tested whether cross-species chimeric organoids could alter the human-specific MEOX1^+^ somite specification timing.

**Figure 7:**
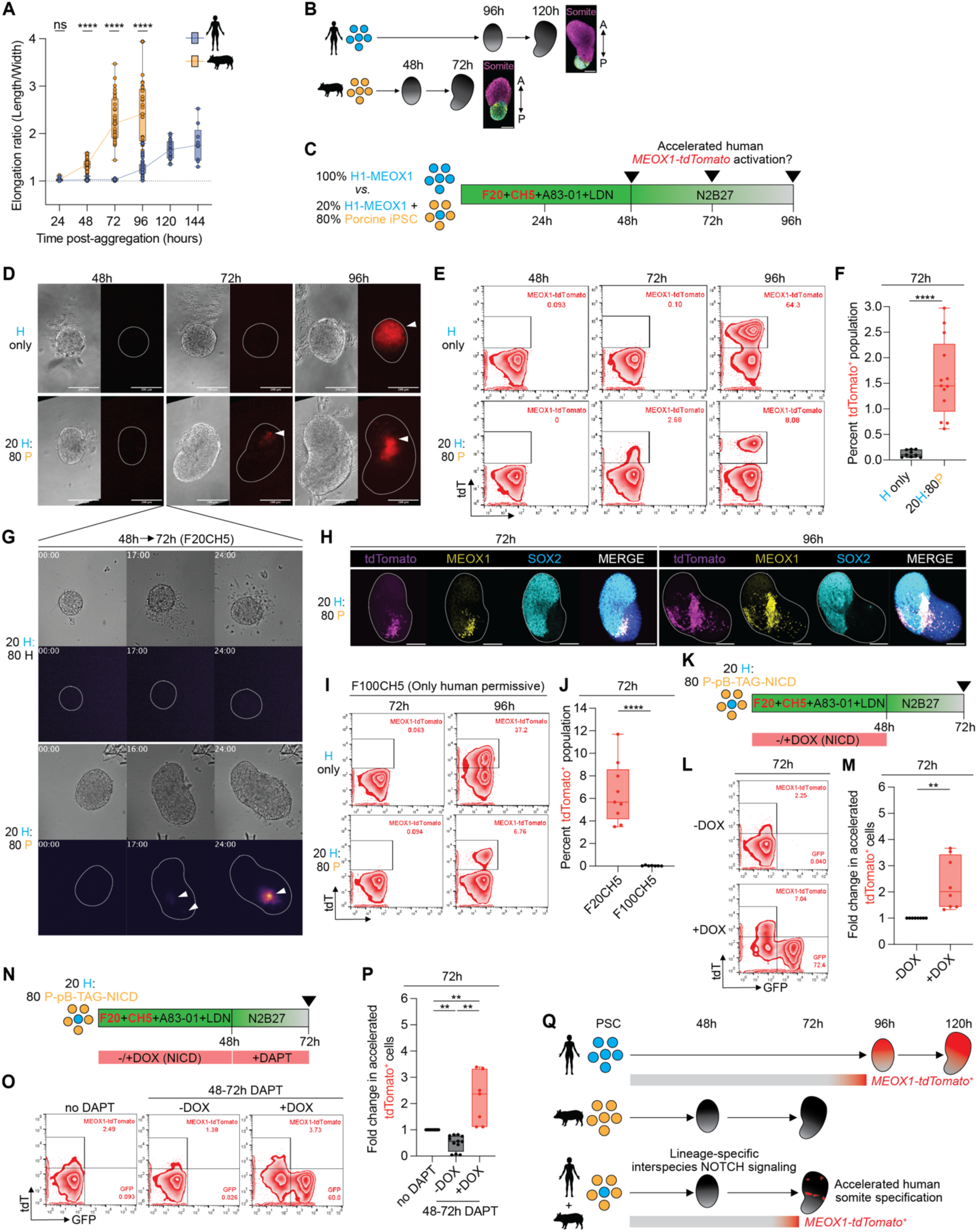
Chimeric trunk organoids reveal non-cell-autonomous regulation of species-specific somitogenesis timing. **(A)** Comparison of axial elongation ratios between human somitoids and porcine TLSs along the differentiation protocol. Human elongation ratio data obtained from data shown in Figure 1D, whereas the porcine elongation ratio data obtained from data shown in Figure 6C. Statistical analysis performed using Welch’s unpaired t-test (ns, not significant; ****p < 0.0001). **(B)** Schematic illustrating the preserved developmental allochrony in near-identical 3D protocols. **(C)** Experimental design for the generation of human-porcine chimeric trunk organoids by co-aggregating 20% H1-*MEOX1-tdTomato* reporter cells with 80% piPSCs (20H:80P) **(D)** Representative Brightfield and tdTomato images of 20H:80P chimeric organoids and human-only controls at 48h, 72h, and 96h post-aggregation. Images shown are representative of >10 chimeric organoids from at least three independent differentiations. **(E)** Representative flow cytometry analysis of MEOX1-tdTomato expression in 20H:80P chimeric organoids and human-only controls at 48h, 72h, and 96h post-aggregation. Data shown is representative of 13 independent differentiations. **(F)** Quantification of MEOX1-tdTomato^+^ human cells at 72h in 20H:80P chimeric organoids compared with human-only controls (N=13). Each dot represents a pool of 4-6 organoids from an independent differentiation. Statistical analysis performed using Welch’s unpaired t-test (****p < 0.0001). **(G)** Representative snapshots of live-cell bioluminescence imaging of time-matched chimeric organoids vs human somitoids differentiated under the same signaling condition. Arrowheads indicate initiation of MEOX1 expression (Related to Video S8). **(H)** Immunofluorescence analysis of 72h and 96h human-porcine chimeric organoids demonstrating co-expression of human MEOX1-tdTomato and endogenous MEOX1. Images shown are representative of >5 independent somitoids. **(I)** Representative flow cytometry analysis of MEOX1-tdTomato expression in 20H:80P chimeric organoids and human-only controls differentiated under the human-only-permissive F100CH5 condition. Data shown is representative of N=9 independent differentiations. **(J)** Quantification of MEOX1-tdTomato^+^ human cells in 72h 20H:80P organoids generated under F20CH5 and F100CH5 conditions. Each dot represents a pool of 4-6 organoids from an independent differentiation (N=9). Statistical analysis performed using Welch’s unpaired t-test (****p < 0.0001). **(K)** Experimental design for the generation of 20H:80P organoids with the piPSC8-pB-TAG-NICD line (20H:80P-pB-TAG-NICD) with or without the addition of Doxycycline (DOX) between 0-48h post-aggregation. **(L)** Representative flow cytometry analysis of MEOX1-tdTomato expression in 72h 20H:80P-pB-TAG-NICD organoids in the absence or presence of DOX. Data shown is representative of N=8 independent differentiations. **(M)** Quantification of MEOX1-tdTomato^+^ cells in 72h 20H:80P-pB-TAG-NICD organoids in the absence or presence of DOX. Each dot represents a pool of 4-6 organoids from an independent differentiation (N=8). Statistical analysis performed using ratio paired t test (**p < 0.01). **(N)** Experimental design for the transient inhibition of NOTCH signaling in 20H:80P-pB-TAG-NICD organoids using the γ-secretase inhibitor DAPT between 48-72 h post-aggregation, in the absence or presence of DOX from 0-48h post-aggregation. **(O)** Representative flow cytometry analysis of MEOX1-tdTomato expression in untreated (-DAPT) and transiently DAPT-treated 20H:80P-pB-TAG-NICD organoids in the absence or presence of DOX. Data shown is representative of N=12 (-DAPT *vs*. +DAPT-DOX) and N=7 (-DAPT *vs.* +DAPT-DOX *vs.* +DAPT+DOX) independent experiments. **(P)** Quantification of MEOX1-tdTomato^+^ cells in untreated (-DAPT) and transiently DAPT-treated 20H:80P-pB-TAG-NICD organoids in the absence or presence of DOX. Each dot represents a pool of 4-6 organoids from an independent differentiation. N=12 (-DAPT *vs*. +DAPT-DOX) and N=7 (-DAPT *vs.* +DAPT-DOX *vs.* +DAPT+DOX). Statistical analysis performed using ratio paired t test (**p < 0.01). **(Q)** Proposed model illustrating non-cell autonomous regulation of species-specific somitogenesis tempo. Scale bars=100 μm unless otherwise indicated.

### Chimeric trunk organoids reveal non-cell-autonomous regulation of species-specific somitogenesis timing

We asked whether a faster surrounding porcine cellular environment could alter the timing of human somite fate specification. We generated interspecies chimeric organoids by co-aggregating undifferentiated H1-*MEOX1* reporter cells with piPSCs while maintaining a constant initial aggregation size of 200-250 cells. We chose the induction cocktail (F20CH5) as it was permissive to both human and porcine somite specification (**Figures 4C, 6A, and 7C**).

Strikingly, when 20% H1-*MEOX1* cells were mixed with 80% piPSCs (20H:80P hereafter), we consistently observed a population of human MEOX1^+^ cells first emerging as early as 72h post-aggregation (**Figure 7D**). Compared to human-only somitoids that show little-to-no *MEOX1* expression until 96h, this suggested that the abundant neighboring porcine cells accelerated human somite differentiation timing *in vitro* (**Figure 7D**). Flow cytometry analysis detected ∼1.5-3% MEOX1^+^ cells in the 72h 20H:80P chimeric organoids *vs.* less than 0.1% in stage-matched human somitoids (**Figure 7E-F**). Live-cell bioluminescence imaging of 48-72h chimeric organoids confirmed that MEOX1^+^ cells first emerged as early as ∼60-63h post-aggregation (815 ± 116 minutes post-48h feed), ∼14 hours earlier than F20CH5 human somitoids (**Figures 7G, S7A, and 4K, Video S7**).

Immunofluorescence analysis demonstrated that accelerated MEOX1-tdTomato^+^ cells were bona fide endogenous MEOX1^+^ in 72h and 96h chimeric organoids (**Figure 7H**), as the MEOX1 antibody used specifically recognized human, but not porcine, MEOX1 expression. To confirm that the accelerated MEOX1^+^ cells represented true somitic fate, we performed immunofluorescence against two other somite markers FOXC2 and PAX3 in the chimeric organoids. Our data revealed that this accelerated MEOX1 activation represented an early somitic fate ^21,70,71^, with the MEOX1^+^ cells co-expressing FOXC2, but negative for PAX3 (**Figure S7B**), a pattern consistent to that observed in 96h human somitoids (**Figure S7C**).

To test if the acceleration phenotype was dependent on the proportion of surrounding porcine cells, we generated chimeric organoids at different inter-species ratios (from 5% to 80% human cells). Flow cytometry confirmed that the fraction of accelerated MEOX1⁺ cells increased with the proportion of porcine cells used at the time of PSC aggregation (**Figure S7D**). To determine if this acceleration was also dependent on the fate of the neighboring porcine cells, we generated chimeric organoids under an FGF2-WNT signaling balance favoring only human, but not porcine, somite specification (F100CH5) (**Figures S6B-C**). Under this condition, we detected little-to-no acceleration of human MEOX^+^ cells (**Figure 7I-J**). Immunofluorescence analysis confirmed that F100CH5 chimeric organoids specified little-to-no PAX3^+^ cells (**Figure S7E**), suggesting that the surrounding porcine cells needed to specify the somitic fate to trigger an acceleration of the human-specific somitogenesis timing.

We next asked if increasing the fraction of surrounding porcine cells that specified the somitic lineage could enhance this cross-species acceleration phenotype. Previous literature has shown that NOTCH signaling promotes mesoderm specification ^8,16,72–86^. Therefore, we reasoned that transient overactivation of NOTCH signaling in the surrounding porcine cells could trigger enhanced porcine somitic differentiation. To this end, we generated a piPSC line conditionally expressing the intracellular domain of human NOTCH1 (NICD) under the control of doxycycline (DOX) (**Figure S7F**). Indeed, transient induction of NICD from 0-48h post-aggregation resulted in a significant increase in FOXC2^+^ somite fate specification in porcine-only organoids (+DOX *vs.* -DOX, **Figure S7G-H**). Generating 20H:80P chimeric organoids under the F20CH5 signaling condition, but with transient NICD activation only in the surrounding porcine cells resulted in a ∼2-3-fold increase in the subset of accelerated human MEOX1^+^ cells at 72h (**Figure 7K-M**). This phenotype was also associated with a significant increase in FOXC2^+^ somite cells in the chimeric organoids (**Figure S7I**). Together, our results confirm that acceleration of the human somite specification timing depended not only on the proportion of surrounding porcine cells, but also on the fraction of those cells adopting a somitic fate.

To determine whether this fate acceleration was accompanied by a faster human segmentation clock, we generated human-porcine chimeric organoids using the human *HES7* reporter line and performed bioluminescence imaging from 48-72h post-aggregation (**Figure S7J**). Despite the earlier onset of somitic fate, the human segmentation clock periodicity was comparable between chimeric and human-only organoids (**Figure S7K**). These data indicate that the observed MEOX1^+^ acceleration occurred independent of a change in segmentation clock periodicity.

We asked whether NOTCH signaling itself would be involved in mediating this cross-species acceleration cue, given its well-established role in regulating cell-cell communication and somite specification ^16^. Because NOTCH signaling also regulates somite differentiation cell-autonomously through activation of somite-specific gene networks ^8,16,72–86^, we reasoned that a transient inhibition of this pathway within a defined window would allow us to test its non-cell-autonomous role in regulating somitogenesis timing while minimizing disruption of intrinsic somite specification programs. To identify this window, human somitoids were treated with the γ-secretase inhibitor DAPT for only 24 hours during different stages of differentiation (0-24h, 24-48h, or 48-72h), and *MEOX1* activation was quantified at 96h post-aggregation through flow cytometry (**Figure S7L**). We reasoned that treatment windows that significantly impaired *MEOX1* activation would likely reflect intrinsic disruption of human somitogenesis and would therefore be unsuitable for subsequent chimera experiments.

DAPT treatment from 0-24h or 24-48h markedly reduced *MEOX1* activation in human somitoids, whereas 48-72h treatment had no significant effect (**Figure S7M**). Therefore, we performed chimeric experiments with transient NOTCH inhibition between 48-72h post-aggregation (**Figure 7N**). Compared to untreated chimeric organoids, DAPT treatment significantly attenuated the acceleration of human MEOX1^+^ fate specification (**Figures 7O-P**) without a significant change in the proportion of FOXC2^+^ fate specification (**Figure S7N**, 48-72h DAPT -DOX *vs.* -DAPT). This suggested that the impaired acceleration was not due to a reduced number of overall somite cells, but rather, due to the specific inhibition of the cross-species acceleration cue. Interestingly, inducing NICD in the surrounding porcine cells (+DOX) prior to DAPT treatment fully rescued the proportion of accelerated human MEOX1^+^ cells accompanied by a significant increase in FOXC2^+^ fate specification (**Figures 7O-P and S7N**, 48-72h DAPT -DOX *vs.* +DOX). Together, these results identify NOTCH signaling as a mediator of the cross-species acceleration cue from neighboring porcine somitic cells.

Collectively, we propose a model in which species-specific somitogenesis timing is shaped by mesoderm/somite-derived, NOTCH-dependent, intercellular communication (**Figure 7Q**).

## Discussion

In this study, we define a signaling logic based on fine-tuning the FGF2 and WNT signaling pathways, and how that balance influences human somite specification and subsequent axial elongation. Successful somitoid development correlated with the proportion of MEOX1^+^ cells present at 96h post-aggregation, identifying early somite commitment as a key determinant of proper somitogenesis. Robust segmentation occurred only when ∼30-50% of the somitoid had activated MEOX1 by 96h, which depended on precisely balancing the opposing effects of the two pathways. Excessive commitment likely depleted the progenitor pool required for continued elongation, whereas insufficient commitment failed to establish a sufficiently robust somitic domain for stable segmentation.

Furthermore, we show that this signaling logic is conserved and could be tuned to generate the porcine TLS model. Specifically, porcine aggregates underwent robust somitic differentiation only under conditions of reduced FGF2 or increased WNT signaling relative to those optimal for human somitoids. Previous literature has shown that mouse ESC-derived TLSs can form with 3μM CHIR99021 in the absence of exogenous FGF signaling, and more recently, porcine, bovine, and ovine ESC-derived TLSs could be generated using species-specific balances of CHIR99021 and FGF signaling ^34,35,38^ (**Table S1**). Together with our work, these studies suggest that different species show differential sensitivities in responding to the FGF and WNT signaling pathways, therefore requiring a species-specific balance to permit proper somite specification.

Importantly, our cross-species axial trunk organoid platform recapitulated developmental allochrony ^41–45,87^, with porcine TLSs differentiating approximately twice as fast as human somitoids under near-identical culture conditions. We leveraged this system to generate cross-species chimeras, and revealed non-cell-autonomous regulation of human somite specification timing. Recent reports have alluded to cell autonomous regulators of developmental timing at the species level ^23,42,44,46–49,51,52,54,88^. However, recent comparative studies increasingly suggest that developmental timing is not governed by a single organism-wide regulator, but instead emerges from cell-type-specific processes that can include intercellular communication ^50,53^. These findings are in line with our data and with previous work showing accelerated 2D human neuronal differentiation when surrounded by mouse neighbors *in vitro* ^89^.

This developmental timing acceleration phenomenon is, at least in part, dependent on NOTCH signaling. Studies have shown that oscillation timing of the NOTCH target *HES7* scales with developmental timing across species ^23,42^. Yet, both our data and previous work indicate that species-specific clock periodicity is largely resistant to alteration by by neighboring cells of another species ^23,55^. The ability of porcine cells to accelerate human somite specification without measurably accelerating the human segmentation clock therefore suggests a clock-independent role for intercellular NOTCH signaling in regulating developmental timing. This finding suggests that the non-cell-autonomous regulation described here interacts with cell-intrinsic mechanisms to influence developmental progression. The specific signalling molecule(s) or cue(s) underlying this acceleration phenotype remain to be determined.

Importantly, interspecies chimeras generated through blastocyst complementation have demonstrated that cross-species co-culturing enables human PSC derivatives to match the developmental pace of host embryos, including those of mice, rats, or pigs ^90–99^. These studies reveal two critical observations- First, hPSC derivatives can only exist in a minority population, for example, estimated to vary between 1:1000 and 1:100,000 in whole porcine host embryos ^90–92^. This suggests a “threshold” for xeno-co-development where human PSC-derivatives cannot overwhelm the embryonic host beyond a critical ratio. We observe analogous threshold behavior in our experiments. Second, developmental stage-matching is critical for cross-species integration. Primed or naïve human PSCs efficiently contribute to host peri/post-implantation stage embryos ^100–103^, or the inner cell mass of host blastocysts ^104–110^, respectively. We have previously shown that piPSCs stabilize at an epiblast-like developmental stage ^55,56^, possibly explaining how the human and porcine cells can readily co-develop towards a somitic lineage in our chimeric organoids.

In conclusion, we identified a conserved signaling principle that allows the generalizability of axial trunk organoid generation within and across species, enabling the study of developmental allochrony and identifying cellular-level mechanisms regulating the pace of early embryonic development.

## Limitations of this study

Although our axial trunk organoids recapitulate key features of somitogenesis, they do not fully reproduce embryonic trunk architecture. Human somitoids form a single somite column rather than bilateral somites flanking a neural tube. In contrast, porcine TLSs co-develop somitic and neural tissues but lack the morphologically condensed somites observed in human somitoids. Increasing WNT signaling enhances porcine somitic identity but compromises axial elongation, suggesting that further optimization of signaling and extracellular-matrix composition/architecture will be required to improve porcine TLS organization. Morphological differences between Matrigel-embedded human and porcine organoids limit the extent of direct comparisons that can be drawn between the two models. Importantly, our cross-species chimera experiments reveal non-cell-autonomous contribution to somitogenesis timing *in vitro*, but whether such regulation also operates *in vivo* requires future validation. Finally, our single-cell datasets include somitoids derived from only one male and one female line, and porcine TLS data derived from one female line. This prevents robust assessment of sex-specific or species-wide transcriptional differences associated with trunk morphogenesis. Profiling additional lines from both species will be necessary to define the fundamental mechanisms governing axial development.

## Resource Availability

### Corresponding Author

Further information and requests for resources and reagents should be directed to and will be fulfilled by the corresponding author, Li-Fang (Jack) Chu

## Materials Availability

Plasmids generated in this study have been deposited to Addgene (ID. 264463 and 264464).

## Data and Code Availability

The RNA-seq data described in this study have been deposited in NCBI Gene Expression Omnibus (GEO) and are accessible through accession number GSE346034.

## Acknowledgments

We thank all members of the Chu Laboratory for their valuable comments and discussions that contributed to this study. This research was supported by the Faculty of Veterinary Medicine, University of Calgary (UCVM); the Alberta Children’s Hospital Research Institute (ACHRI); the McCaig Institute for Bone and Joint Health; the Canada Research Chairs Program (CRC; L.-F.C., CRC-2024-00428); the Canada Foundation for Innovation (CFI; L.-F.C., 40653); the Natural Sciences and Engineering Research Council of Canada (NSERC; L.-F.C., RGPIN-2021-02580); the Government of Canada’s New Frontiers in Research Fund (NFRFE-2023-00170); the Revive & Restore Applied Stem Cell Conservation Fund (#2025-102); and the Morgridge Institute for Research. We thank Dr. Pina Colarusso, Dylan Greening, and Nicholas Pittner of the Live Cell Imaging (LCI) Core at the University of Calgary for their assistance with acquiring time-lapse images of human somitoid and porcine TLS morphogenesis. We acknowledge the Centre for Health Genomics and Informatics (CHGI) at the University of Calgary for generating the single-cell RNA sequencing (scRNA-seq) data used in this study.

## Author Contributions

PSR and L-FC conceived and designed the study and PSR wrote the original manuscript. PSR developed, optimized, and led the 2D and 3D differentiation experiments, with assistance from TD, MR, and WL in data curation. JN contributed to the early development of the pTLS experiments. CS produced the recombinant FGF2-G3 used throughout the study. PSR, BM, RF, RD, and RS performed the RNA-seq bioinformatics analyses. RD and BM performed read mapping for the scRNA-seq data, and RD prepared the datasets for GEO submission. JB, RS, HS, and AL provided critical resources, insights, and feedback on the study. All authors read and approved the final manuscript.

## Declaration of generative AI and AI-assisted technologies in the manuscript preparation process

During the preparation of this work, the author(s) used Microsoft Copilot or ChatGPT 6.1 Sol Max for grammar check and editing the main text of the manuscript. In addition, ChatGPT was used to assist in code de-bugging while processing scRNA-seq datasets. The author(s) reviewed and edited the output as needed and take full responsibility for the content of the published article.

## Methods

### Cell lines used in this study and general PSC maintenance

Human embryonic stem cells (ESCs)-H1 and H9 ^65^ and induced pluripotent stem cells (iPSCs)-DF19-11 ^66^, 005B ^67^, SCTi003-A ^68^, UOCi005-A, and UOCi004-A ^69^ were maintained using in-house E8 medium ^67^; commercially available as Essential 8 Medium (Thermo Fisher Scientific, Cat. No. A1517001). Porcine iPSC line 8 (piPSC8) was maintained using in-house E8 medium supplemented with 5 ng/mL Activin A (Qkine, Cat. No. Qk005-0100), 2.5 μM IWR1 (Sigma, Cat. No. I0161) and 0.5% Bovine Serum Albumin (BSA) (Sigma, Cat. No. A7030) ^56^. All cell lines were grown on Matrigel (0.5 μg/6-well plate, BD Bioscience) coated tissue culture plates with daily medium feeding. Human cells were passaged every 2 to 3 days with 0.5 mM EDTA (Invitrogen, Cat. No. 15575-038) in 1x PBS (-/-) (Thermo Fisher Scientific, Cat. No. 14190250) at 1:6 to 1:12 ratio for maintenance. SCTi003-A was initially thawed on *mTeSR Plus* (StemCellTechnologies, Cat. No. 100-0276) and gradually transitioned to E8 medium over 1-2 passages before initiating somitoid differentiation. Porcine iPSCs were always passaged with TrypLE™ Express (Thermo Fisher Scientific, Cat. No. 12605028). To do this, cells were singularized with TrypLE^TM^ Express, resuspended using PBS supplemented with 1% FBS (Sigma, Cat. No. ES-009-B) and spun at 250xg for 5 minutes. Following resuspension of the cell pellet in PBS+1%FBS, the cell concentration was determined using an automated cell counter (Corning, Cat. No. 76200-994) and cells were passaged in the appropriate media supplemented with 10 μM Y-27632 (Tocris Biosciences, Cat. No. 1254). PSC maintenance and subsequent differentiations were carried out in a Heracell 160i humidified incubator at 37°C and 5% CO2. All PSC lines used in this study were regularly tested and reported negative against Mycoplasma contamination using both a Lonza mycoplasma detection kit (Lonza, Cat. No. LT07-318). Specific details on all media components used in this study can be found in **Table S6**.

### Gene Targeting and Construction of the *MEOX1-NanoLuc-2A-tdTomato* Reporter Cell Line

*MEOX1-NanoLuc-2A-tdTomato* donor vector (Addgene 264463) with ∼880 bp homology arms on each side of the stop codon was synthesized and cloned into a gene targeting vector backbone. CRISPR-Cas9 mediated gene targeting experiments were performed as previously described ^66,111^. For electroporation, 2.5 × 10^6^ cells were mixed with 7.5 μg of pCMV-hCas9 plasmid (Addgene, plasmid 41815), 7.5 μg of gRNA construct (Addgene 264464), and 15 μg of donor DNA template in a total of 500 μL of cell/DNA suspension and transferred to a 4-mm cuvette (Bio-Rad, Cat. No. 1652008). The cell suspension was electroporated with a Gene Pulser Xcell Electroporation Systems (Bio-Rad, Cat. No. 1652660). Electroporation parameters used were 250 V, 500 μF, and infinite resistance. Cells were then plated into Matrigel-coated culture dishes in E8 medium supplied with 10 μM Y-27632 overnight. Fresh medium was changed daily. Geneticin selection (Thermo Fisher Scientific, Cat. No. 10131027, 100 μg/mL) was started three days after electroporation. Geneticin-resistant colonies were picked 10 to 12 days later. Correctly targeted clones were identified by a junction PCR. Clone 12 was verified as a correctly targeted clone with normal karyotype (Figure S4B) and was used for all the experiments in this study. All DNA oligos were synthesized from Integrated DNA Technologies (IDT). Oligo sequences are listed in table S7. The pCMV-hCas9 plasmid was a gift from George Church ^112^. All plasmids reported in this study and their sequences are available at Addgene (ID. 264463 and 264464) or upon request.

### Human somitoid generation and analysis

A detailed step-by-step protocol to generate human somitoids from H1 hESCs has been described in STAR protocols ^113^. This protocol is highly reproducible and at least six lab members can perform this protocol independently. Briefly, once H1 hESCs reached 70-80% confluency, they were washed once with 1X PBS (-/-) and incubated in TrypLE^TM^ Express for 10-12 minutes at 37°C. Subsequently, cells were dissociated further by manual pipetting with a P1000 2-3 times and neutralized with PBS+1% FBS. Cells were spun down at 250xg for 5 minutes and resuspended in PBS+1%FBS and the concentration was determined. An appropriate amount of cells was added to the somitoid differentiation media (N2B27 base, see below) supplemented with 10 μM Y-27632 to achieve a final concentration of 4-5 cells/μL. 50 μL of this cell suspension (200-250 cells) was seeded into individual wells of an ultra-low attachment Nunc 96U-bottom plate (Thermo Fisher Scientific, Cat No. 174929) and the plate was spun at 150 g for 4 minutes to collect the cells at the center of the well. After 24h, 150 μL of somitoid differentiation media without Y-27632 was added. 48h post-differentiation, 150 μL of the media was replaced with 150 μL of N2B27. At 72h, 150 μL of the media was once again replaced with fresh N2B27. At 96h post-differentiation, the organoids break A-P symmetry with one end (anterior) composed of early somite cells and the other (posterior) composed of NMPs. At this stage, if the medium was simply replaced with 150 μL fresh N2B27, the somitoids grow into a teardrop morphology at 120-144h. If 150 μL N2B27 was supplemented with 10% Matrigel (Corning, Cat. No. 356231), somitoids begin elongating along the A-P axis showing periodic formation of condensed somites over the next 48h. The media was not replaced after the 96h timepoint. For all FGF2 and CHIR99021 titration experiments, the composition of the differentiation media was changed only for the first 48h, leaving the rest of the protocol unchanged.

The N2B27 media consists of a 1:1 combination of DMEM/F12 (Thermo Fisher Scientific, Cat. No. 11330-032) and Neurobasal media (Gibco, Cat. No. 21103-049) supplemented with 100x B-27 supplement (Gibco, Cat. No. 17504-044) and 200x N-2 supplement (Gibco, Cat. No. 17502-048), together with 100x concentrations each of GlutaMAX (Gibco, Cat. No. 35050-061), non-essential amino acids (NEAA) (Gibco, Cat. No. 11140-050), and Sodium Pyruvate (Gibco, Cat. No. 11360-070). The somitoid differentiation media consists of N2B27 supplemented with 100 ng/mL FGF2, 5 μM CHIR99021, 2 μM A83-01, and 100 nM LDN. Specific details on all small molecules, media, and supplements used in this study can be found in **Table S6**.

For quantifying the elongation ratios of the Matrigel-embedded somitoids, line ROIs were drawn along the long axis of the somitoid (recorded as “Length”) and along the diameter of a newly formed somite perpendicular to the elongation axis (recorded as “Width”). For non-Matrigel-embedded somitoids, the length of the long axis of the organoid was recorded as “Length”, and the width of anterior end of teardrop morphology (bulkier end) perpendicular to the axis was recorded as “Width”. The elongation ratio was calculated as a ratio of Length-to-Width and the mean ± standard deviation was recorded for all timepoints/cell lines. Statistical testing was performed using a Ratio paired Student t-test. The final graphs were generated using GraphPad Prism (v10.2.3). All brightfield and tdTomato images were captured using the Zeiss Axio Vert.A1 Epifluorescnece microscope and the Zen3.10 software. All final images were processed and exported using ImageJ v2.16.0/1.54p.

To determine the percentage of tdTomato^+^ area in somitoids, brightfield images were opened in ImageJ and used to draw an ROI around the entire somitoid (recorded as total somitoid area). The corresponding tdTomato images were used to draw an ROI to record the tdTomato*^+^* area. Percent tdTomato was subsequently calculated using these two quantifications. Statistical testing was performed using an unpaired Student t-test with Welch’s correction.

### Porcine Trunk-like Structure (TLS) generation and human-porcine chimeric experiments

A detailed protocol to generate porcine TLSs from porcine iPSCs (piPSCs) has been described in the same STAR protocols ^113^. The starting cell density prior to initiating differentiation is extremely important. Underconfluent cultures (30-40% confluent, <1.2 × 10^6^ cells/6-well) result in organoids that don’t break symmetry whereas overconfluent cultures (80-90% confluent, >1.6 × 10^6^ cells/6-well) result in pan-neuronal organoids ^113^. Once piPSCs reached 50-60% confluency (1.2-1.5 × 10^6^ cells/6-well), the cells were washed once with 1X PBS (Mg/Ca-) and incubated in TrypLE^TM^ Express for 10-12 minutes at 37°C. Cells were dissociated further by manual pipetting with a P1000 pipette 2-3 times and neutralized with PBS+1% FBS. Cells were spun down at 250g for 5 minutes and resuspended in PBS+1%FBS for another round of spinning the cells at 250g for 5 minutes. Following two washes, cells were resuspended in 1 mL of PBS+1%FBS and the concentration was determined. An appropriate amount of cells was added to the TLS differentiation media (N2B27 base supplemented with 20 ng/mL FGF2, 5 μM CHIR99021, 2 μM A83-01, and 100 nM LDN) supplemented with 10 μM Y-27632 to achieve a final concentration of 4000-5000 cells/mL. 50 μL of this cell suspension (200-250 cells) was seeded into individual wells of an ultra-low attachment Nunc 96U-bottom plate and spun at 150g for 4 minutes to collect the cells at the center of the well. After 24h, 150 μL of TLS differentiation media without Y-27632 was added. At 48h post-differentiation, the organoids break A-P symmetry. At this stage, if the medium is simply replaced with 150 μL fresh N2B27, the porcine TLSs grew into a teardrop morphology at 72-96h. If 150 μL N2B27 was supplemented with 10% Matrigel (Corning, Cat. No. 356231), TLSs show co-development of a neural tube-like structure alongside a somite compartment over the next 48h. The media was not replaced after the 48h timepoint. For all FGF2 and CHIR99021 titration experiments, the composition of the differentiation media was changed only for the first 48h, leaving the rest of the protocol unchanged

For generating human-porcine chimeric organoids, both H1-MEOX1 reporter and parental piPSCs were singularized on Day0 using TryPLE^TM^ Express and resuspended using PBS+1%FBS as previously described. The two PSC lines were mixed in the desired ratio while keeping the starting density at 250 cells/well using the porcine-specific differentiation media and the protocol was carried out as described above. All brightfield images and fluorescence images were captured using the Zeiss Axio Vert.A1 Epifluorescnece microscope and the Zen3.10 software. All final images were processed and exported using ImageJ v2.16.0/1.54p.

To establish a piPSC line overexpressing human NICD, the pB-TAG-hNICD (Addgene #130934) was co-electroporated with a plasmid encoding pCMV-HypBase transposon into piPSC8 followed by 1.0 µg/mL puromycin selection for 5-7 days. Subsequently, a stable clonal line was selected based on the uniformity of GFP expression following Doxycycline (DOX) treatment at a concentration of 2000 ng/µL for 24 hours. For porcine TLS and human-porcine chimera experiments, DOX treatment was performed at a concentration of 400 ng/uL between 0-48h post-aggregation, followed by serial dilution with N2B27 until 72h. For NOTCH signaling inhibition experiments, the γ-secretase inhibitor DAPT (Tocris biosciences, Cat. No. 2634) was used at 5 μM final concentration and the -DAPT controls treated with an equivalent concentration of DMSO.

### 2D PSM-somite differentiation

2D monolayer differentiation of the H1*-MEOX1-NLuc-2a-tdTomato c12* line to the somite lineage was performed as described previously ^24,33^. Briefly, undifferentiated PSCs were singularized and seeded into Matrigel-coated 6 well plates with E8 medium supplemented with 100 ng/mL ActivinA, 3 μM CHIR99021 (Bio-Techne, Cat. No. 4423), and 10 μM Y-27632 (termed Mesendoderm media) for the first 24h. After 24h, the medium was changed to E6 (E8 minus FGF2 and TGF β1) supplemented with 100 ng/mL FGF2-G3 (Samper Lab, University of Calgary), 3 μM CHIR99021, 2 μM A83-01 (Bio-Techne, Cat. No. 2939), and 100 nM LDN (Tocris Biosciences, Cat. No. 6053) (termed PSM media) for an additional 24h. Next day, the medium was changed to E6 supplemented with 1 μM PD0325901 (Bio-Techne, Cat. No. 4192), 2.5 μM IWR1 (Bio-Techne, Cat. No. 3532), 2 μM A83-01, and 100 nM LDN (termed Somite media) for 24h. A detailed list of all small molecules used in this study can be found in **Table S6**.

### Flow cytometry

For 2D differentiation, on each day of the differentiation, cells were singularized using TrypLE^TM^ Express. For flow cytometry of human somitoids and human-porcine chimeric organoids, six aggregates per condition/timepoint were transferred into 1.7 mL Eppendorf tubes and washed once with 1x PBS prior to dissociation using TrypLE^TM^ Express. The percentages of tdTomato^+^ cells were measured by Attune Flow Cytometers (Flow Cytometry Core Facility, University of Calgary). All Flow Cytometry data was analyzed using the FlowJo^TM^ 10.10.0 software.

### Reverse Transcription and qPCR analysis

Cell lysis and RNA isolation were performed using the Single cell-to-CT qRT-PCR kit (Invitrogen, Cat. No. 4458237). Briefly, three porcine organoids were collected per group (with or without DOX) from 4 independent differentiation experiments at 48h-post aggregation. Organoids were lysed using a Cell lysis solution premixed with DNase I and incubated at room temperature for 30 minutes. Subsequently, the lysates were pipetted approximately 20 times to homogenously lyse the cells before the addition of a Stop solution. Lysates were stored at −20°C or −80°C for later processing. 4 µL of each lysate was combined with 1 µL of the LunaScript® RT SuperMix (NEB, Cat. No. E3010S) for reverse transcription. The reverse transcribed cDNA was diluted 10-fold and 2 μL of the diluted cDNA was subsequently used in each of the triplicate qPCR reactions with NICD-specific primers (200 nM) using the Luna® Universal qPCR Master Mix (NEB, Cat. No. M3003S). qPCR was performed and analyzed using a StepOnePlus Real-Time PCR System (Thermo Fisher Scientific). All DNA oligos were synthesized by IDT and are listed in **Table S7**.

### Live imaging of human somitoids and porcine TLSs

Human somitoids or porcine TLSs were generated and cultured until the 96h or 48h timepoint, respectively. The media was then exchanged with fresh N2B27 with or without 10% Matrigel and the plate was returned back to the incubator for 30 minutes prior to live imaging to allow solidification of the Matrigel. Subsequently, the plate was placed in an environment-controlled stage (maintained at 37°C and 5% CO2) of an Olympus IX85 microscope. Brightfield imaging was performed for 24 hours with a 1 ms exposure using a 2x objective and images were taken every 10 minutes. The z focus for each well was set manually. The resulting hyperstacks were further processed and exported as a movie using ImageJ v2.16.0/1.54p.

### *MEOX1* and *HES7* bioluminescence imaging and analysis

For *MEOX1* bioluminescence imaging, somitoids were set up and cultured until 72h. At 72h, the tip of a P200 pipette was cut and used to transfer individual somitoids with 50 μL of media into a separate 96 U-bottom plate. 150 μL fresh N2B27 supplemented with 1:200 dilution of Vivazine (Promega, Cat. No. N2581) was added to the transferred somitoid and subsequently placed in an environment-controlled stage (maintained at 37°C and 5% CO2) of a GloMAX Galaxy imaging system (Promega, Cat. No. GM4000), or the GloMAX Explorer Luminometer/Fluorometer Instrument (Promega, Cat. No. GM3510). For GloMAX Galaxy, live imaging was performed for a total of 24-48 hours with brightfield (exposure-0.5 ms) and luminescence (exposure-800 s) images taken every 15 minutes. The resulting images were stacked together in ImageJ to generate a time-lapse movie. MEOX1 initiation time was determined using the time-lapse movie when the first *NLUC^+^* cells emerged. To generate a trace of the bioluminescence signal over time, the luminescence movies were first stabilized using *StackReg* plugin (mode=Rigid body). An ROI was generated around the entire somitoid and the multi-measure function was used to quantify the signal strength for all timepoints. For GloMAX Explorer experiments, samples were imaged using the same Vivazine concentration, with the default parameter for 96-well Lid-ON setting and an integration time of 4 seconds. Each well is recorded with an interval of 5 minutes with continuous looping for at least 24-33 hours. The final graphs were generated using GraphPad Prism (v10.2.3). Data quantification represents replicates from at least two-three independent experiments.

For the *HES7* bioluminescence imaging, somitoids were cultured until 96h and the ones that broke symmetry were transferred to a separate plate as described previously. 150 μL fresh N2B27 supplemented with 1:200 dilution of Vivazine was added to the somitoids and subsequently imaged using the GloMAX Galaxy or GloMAX explorer using the same imaging parameters as described above. After importing the GloMAX Galaxy images as a stack into ImageJ, the luminescence channel was stabilized using the *StackReg* plugin (mode=Rigid body). Following stabilization, a line-ROI was created along the A-P axis of the somitoid to generate a kymograph using the Reslice function. Three line-ROIs were created across the kymograph at different positions along the A-P axis (perpendicular to the axis) to plot the mean and standard deviation of the oscillatory HES7 signal over time. The periodicity of these oscillations was quantified by measuring the time between two subsequent HES7 peaks and was averaged across the three line-ROIs. The final graphs were generated using GraphPad Prism (v10.2.3).

For the GloMAX Explorer experiments, time-course *HES7* luminescence signals were detrended using a bandpass filter implemented in Perl. For each sample, the raw data were first high-pass filtered by subtracting, at each time point, the mean value over a broadly localized window around that time point. These results were then low-pass filtered via Gaussian smoothing over a much smaller localized window. All human and porcine data were processed using the same window sizes: ±45 time points for the high-pass filter and ±3 time points for the low-pass filter. The detrended data were then imported into GraphPad Prism (v10.2.3) for visualization. The code for detrending raw data, as well as example inputs and outputs, is available on GitHub (https://github.com/stewart-lab/Detrending).

The detrended luminescence data were fitted using polynomial regression to reduce artifact noise and emphasize the main peaks and valleys. The base lm function in R (version 2024.04.2+764) was used with a polynomial degree of 20 by default. Based on the raw data, a degree of 20 was sufficient to capture the main patterns across all luminescence datasets while maintaining reasonable computational complexity. The resolution of the fitted data was increased to one-minute intervals rather than five-minute intervals, allowing for more accurate estimation. By determining the derivative and calculating its roots, a lagged difference of the fitted data was generated to identify peaks and valleys. Peaks were identified as “+ to −” sign changes, corresponding to transitions from increasing to decreasing signal, whereas valleys were identified as “− to +” sign changes, corresponding to transitions from decreasing to increasing signal. Peak-to-peak time, valley-to-valley time, peak heights, and valley depths were then calculated. All luminescence data presented were normalized from minimum to maximum signal and are shown as mean ± SD from 5-15 replicate samples per experiment. Data quantification represents replicates from at least two-three independent experiments.

### Immunofluorescence, Confocal Imaging, and Image Analysis

Organoids at the desired stage were transferred into 1.7 mL Eppendorf tubes and washed twice with PBS (-/-) before fixing them in BD Cytofix/Cytoperm™ Fixation Solution (BD Biosciences, Cat. No. 554722) overnight at 4°C. The following day, organoids were washed twice in PBS (-/-) and permeabilized using 0.2% TritonX-100 in PBS for 1 hour at room temperature. Subsequently, the somitoids were blocked using the blocking buffer (PBS supplemented with 2% BSA and 1% FBS) for 2 hours at room temperature before incubating with an anti-SOX2 antibody (1:1000, Invitrogen), anti-TBXT antibody (1:100, R&D Systems), anti-MEOX1 antibody (1:1000, Invitrogen), anti-NLUC (1:1000, R&D Systems), anti-dsRed (1:1000, Takara Bio), anti-Phalloidin488 (1:1000, Invitrogen), anti-FOXC2 (1:100, R&D Systems), anti-PAX3 (1:100, DSHB) overnight at 4°C. Next day, somitoids were washed thrice with the blocking buffer before incubating with Alexa Fluor 488 anti-goat IgG (1:500, Invitrogen), Alexa Fluor 488 anti-Mouse IgG (1:1000, Invitrogen), Alexa Fluor 488 anti-Sheep (1:500, Invitrogen) Alexa Fluor 568 anti-Mouse IgG (1:1000, Invitrogen), Alexa Fluor 568 anti-Rabbit IgG (1:1000, Invitrogen), Alexa Fluor 647 anti-Rat IgG (1:1000, Invitrogen), Alexa Flour 647 anti-Sheep (1:500, Invitrogen) with Hoechst (1:1000, Sigma) for 2 hours at room temperature. After 2 hours, somitoids are washed thrice in PBS (-/-) for 5 minutes each before mounting onto concave microscope slides (Thermo Fisher Scientific, Cat. No. S99369) using the SouthernBiotech™ Fluoromount-G™ Slide Mounting Medium (Thermo Fisher Scientific, Cat No. OB100-01) and stored in 4°C until imaged. All images were acquired using the 5x objective of CellDiscoverer7 laser scanning confocal microscope (Zeiss) belonging to Alex Lohman’s group at the University of Calgary. Final images were processed and exported using ImageJ v2.16.0/1.54p. For quantifying the percentages of area of somitoids/TLSs that are positive for a given marker, the maximum projection of the z-stack of relevant images was used. For each organoid, an ROI was drawn around the entire organoid (recorded as total area), along with an ROI that is positive for the marker of interest, and the corresponding percentages were calculated. The final graphs were generated using GraphPad Prism (v10.2.3). A detailed list of all antibodies used can be found in **Table S8.**

### Single cell RNA sequencing and bioinformatic analysis of human somitoids

#### Sample preparation and barcoding

Human somitoids of the relevant stages were collected into ultra-low attachment 1.7 mL Eppendorf tubes (Thermo Fisher Scientific, Cat. No. 07-200-184) and washed twice with PBS (-/-) before incubating with TrypLE^TM^ Express supplemented with 10 μM Y-27632 for 10 minutes at 37°C. Subsequently, organoids were gently dissociated into single cells by triturating with a P1000 LTS pipette 20-30 times. The TrypLE^TM^-cell mixture was neutralized with an equal volume of PBS and placed on ice. The samples were subsequently processed according to the Parse Biosciences® Evercode^TM^ Cell Fixation v4 protocol and stored in −80°C until further downstream processing. For single-cell library preparation, cells were barcoded using the Evercode^TM^ WT kit according to the manufacturer’s instructions.

#### Single-cell sequencing and data processing

For human somitoids, sequencing was performed by Parse Biosciences® and the resulting FASTQ files were processed using the Parse Biosciences Pipeline (v1.5.0, Parse Biosciences). All downstream data processing was performed in Trailmaker^TM^ (Parse Biosciences). Cells were first filtered using a classifier with a false discovery rate (FDR) threshold of 0.01 across all datasets. Cell size distributions were evaluated using a bin step of 200, and dataset-specific minimum number of transcripts per cell thresholds were applied (ranging from ∼853 to ∼1276 for standard samples, with a higher threshold of ∼6825 for Matrigel conditions). Cells with high mitochondrial content were removed using an absolute thresholding approach (bin step = 0.3), with dataset-specific maximum mitochondrial fractions (∼0.043-0.089). Low-quality cells were further excluded based on gene-UMI relationships using spline regression with stringent p-value thresholds (p < 5 × 10⁻⁴ across datasets). Doublets were identified and removed using probability thresholds ranging from 0.66 to 0.82, depending on the dataset. Datasets were integrated using Seurat-based workflows implemented within TrailMaker. Gene expression values were log-normalized, and the top 2,000 variable genes were used for integration. Batch correction was performed using Harmony, followed by dimensionality reduction using reciprocal PCA (30 principal components). Cells were embedded using UMAP with a cosine distance metric and a minimum distance of 0.3. Clustering was performed using the Leiden algorithm at a resolution of 0.8. The resulting leiden clusters were analyzed for marker gene expression and cell identities were assigned corresponding to Neuromesodermal progenitors (NMP)/Posterior PSM, Presomitic mesoderm (PSM), Anterior PSM/Early somite, Somite, and Late somite populations. Pseudotime analysis was performed using Trailmaker, and the NMP/Posterior PSM cell cluster was used as biological start cluster. Differential gene expression analysis of every cell type cluster against every other cluster is outlined in **Table S2**.

#### Gene ontology analysis

Differential expression analysis between H9 and H1 somitoids was performed in Trailmaker^TM^, and the resulting gene list was exported and analyzed in R studio. Differentially expressed genes (DEGs) were filtered based on log₂ fold-change (*logFC*) thresholds to identify upregulated and downregulated gene sets. Genes with *logFC* > 0.15 were classified as upregulated, and genes with *logFC* < 0.15 were classified as downregulated. Gene Ontology (GO) enrichment analysis was performed using the *clusterProfiler* package in R with the human annotation database *org.Hs.eg.db*. Enrichment was conducted using the enrichGO function with gene symbols specified as the key type (*keyType = “SYMBOL”*), focusing on the Biological Process (BP) ontology. Multiple testing correction was applied using the Benjamini–Hochberg (BH) method, and enriched GO terms were considered significant at a q-value cutoff of 0.05. Enrichment results were converted to data frames for downstream analysis and exported into Table S3. Significantly enriched GO terms were visualized using dot plots (*clusterProfiler*), displaying the top ranked biological processes based on adjusted significance values. Upregulated and downregulated gene sets were analyzed independently to identify biological pathways preferentially associated with each condition.

### Bioinformatic comparison of human somitoids to CS12-16 human embryos

#### Human embryo dataset processing and UMAP construction

Published human embryo single-cell RNA-seq data (GEO: GSE157329) ^59^ were imported into R (version 2024.04.2+764) and processed using Seurat. Raw UMI counts were loaded from the Matrix Market file (GSE157329_raw_counts.mtx.gz) and gene/cell annotations were imported from accompanying metadata tables (*GSE157329_gene_annotate.txt.gz, GSE157329_cell_annotate.txt.gz*). Gene names were set to gene_short_name and made unique using make.unique, and cell barcodes were assigned using *cell_id*. To focus analysis on the embryonic region most relevant to somitoid patterning, cells were subsetted to the trunk dissection (*dissection_part == “trunk”*). A Seurat object was generated from the trunk count matrix, and embryo metadata (*final_annotation, stage, embryo, sample*) were added. Quality control metrics included mitochondrial transcript fraction (*percent.mt*, computed using features matching ^MT-), number of detected genes (*nFeature_RNA*), and total UMIs (*nCount_RNA*). Cells were retained if *percent.mt* < 20, *nFeature_RNA* > 200, and *nFeature_RNA* < 6000. Data were then log-normalized (*NormalizeData*), variable features identified (*FindVariableFeatures*), scaled (*ScaleData*), and reduced by PCA (*RunPCA*). UMAP was computed using the first 30 PCs (*RunUMAP(dims = 1:30)),* and the processed trunk Seurat object was saved as an RDS file for downstream mapping and visualization.

#### Data integration for human somitoid and embryo datasets

To compare somitoid transcriptional states with in vivo human somitogenesis, somitoid scRNA-seq data were projected onto this published human embryo trunk dataset using Seurat’s anchor-based reference mapping workflow. Briefly, gene features were first harmonized across datasets. Because the embryo dataset was annotated using gene symbols whereas the somitoid dataset used Ensembl identifiers, Ensembl version suffixes were removed and mapped to HGNC gene symbols using *org.Hs.eg.db* (*mapIds, keytype = “ENSEMBL”, column = “SYMBOL”).* Unmapped genes were retained as Ensembl identifiers, and duplicated symbols were resolved using *make.unique*. The somitoid RNA assay was reconstructed using the renamed count matrix. Both embryo and somitoid objects were restricted to the intersection of shared genes and independently reprocessed using identical parameters: log-normalization (*NormalizeData*), identification of variable features (*FindVariableFeatures, nfeatures = 5000*), scaling (*ScaleData*), and principal component analysis (*RunPCA, npcs = 30*). UMAP was computed on the embryo reference using the first 30 principal components with model retention enabled (*RunUMAP(dims = 1:30, return.model = TRUE*)). Transfer anchors were identified using *FindTransferAnchors* with the embryo dataset as reference and somitoid cells as query, using the intersection of variable features, PCA projection (*reduction = “pcaproject*”), the embryo PCA as reference reduction, and dimensions 1-20. Somitoid cells were then projected into the embryo UMAP space using *MapQuery*, generating a reference-projected embedding (*ref.umap*) and predicted embryo cell-type annotations. For visualization, embryo and mapped somitoid UMAP coordinates were combined. Somitoid custom cell sets were collapsed into a single identity label per cell. Embryo trunk somitic populations (including NMP, PSM, dermomyotome, myotome, sclerotome, and related derivatives) were highlighted in red, somitoid populations in blue, and remaining embryo cells in light grey, enabling direct comparison within a shared transcriptional landscape.

#### Pseudotime trajectory inference for embryo and somitoid cells

Trajectory inference was performed using Slingshot on UMAP embeddings to reconstruct developmental progression within embryo somitic lineages and within somitoid populations, while maintaining a shared coordinate system. Seurat objects were converted to *SingleCellExperiment* objects. For embryo analysis, the embryo UMAP embedding was assigned to the SCE object (*reducedDim(sce_emb, “UMAP”)*), and embryo *final_annotation* labels were used as cluster identities. To reduce instability from very small populations, clusters with fewer than 20 cells were excluded prior to lineage analysis. Embryo cells were then subsetted to relevant somitic and derivative cell types (NMP, pPSM, aPSM, sclerotome.early, sclerotome.late, myotome-1, myotome-2, syndetome, chondrogenic progenitors), and Slingshot was run using UMAP as the reduced dimension, with *final_annotation* as *clusterLabels* and NMP specified as the biological start cluster (*start.clus = “NMP*”). Pseudotime values were extracted from the first inferred lineage (*slingPseudotime()[,1]*) and visualized on UMAP with non-relevant lineage embryo cells shown in grey. For somitoids, Slingshot was run on the mapped somitoid object using the projected UMAP coordinates (*ref.umap*) as the reduced dimension and the collapsed *custom_cellset* labels as cluster identities, with NMP/Posterior PSM specified as the start cluster. Where multiple lineages were returned, a single pseudotime value per cell was derived as the minimum pseudotime across lineages, with infinite values replaced by *NA*. Somitoid pseudotime was then visualized on the shared embryo reference UMAP by plotting embryo cells as a grey background and overlaying somitoid cells colored by pseudotime.

### Single cell RNA sequencing and bioinformatic analysis of porcine TLSs

#### Sample preparation and barcoding

Day 4 Porcine TLSs were singularized using TrypLE Express as described for human somitoids. Subsequently, cells were neutralized with PBS (-/-) and spun at 250 xg for 10 minutes. Subsequently, the supernatant was carefully discarded and cells were resuspended in an appropriate volume of PBS (-/-) and kept on ice. ∼20,000-30,000 cells were loaded for partitioning, barcoding, and library preparation using the Chromium GEM-X Single Cell 3′ Reagent Kit v4 (10x Genomics), according to the manufacturer’s recommended protocol. The final cDNA libraries were assessed for size distribution and quality using the Agilent TapeStation D1000 assay. Libraries were sequenced on an Illumina platform (NextSEq 2000, CHGI, University of Calgary) at a target depth of 20,000 reads per cell.

#### Data processing

To align reads from the 10x genomics data, Star solo version 2.7.10b ^114^ with chemistry v.4 was used and reads were aligned to the swine genome (Sscrofa11.1) ^115^ with the following parameters: --*soloType = CB_UMI_Simple, --soloMultiMappers = EM, --soloUMIdedup = 1MM_CR, --soloFeatures = Gene GeneFull SJ Velocyto, --soloCellFilter = EmptyDrops_CR* to obtain count matrices. Next, background contamination of ambient mRNA was detected and corrected for using SoupX R package version 1.6.2 ^116^ and doublets and multiplets were removed via scDblFinder R package version 1.12.0 ^117^. Cells were further filtered to exclude low-quality cells, empty droplets, and cells with aberrantly high gene counts by removing cells with less than 100 genes or more than 25,000 genes expressed, as well as cells with more than 10% mitochondrial gene expression. We then used Seurat R package version 5 ^118^ to create an object for further processing. Scran R package version 1.26.2 ^119^ was used to normalize cells, and highly variable features (top 2000 genes) were selected via Scry R package version 1.10.0 (doi:10.18129/B9.bioc.scry), which selects based on deviance rather than variance. Cell cycle genes were regressed, and data was scaled using Seurat. Principal component analysis was performed and then the first 20 PCs were used as input for batch correction across the lanes of the same sample with Harmony R package version 1.2.0 ^120^. Batch corrected samples were then used to find K-Nearest-Neighbors, and clustered via the Leiden algorithm ^121^ at a resolution of 0.9.

The resulting leiden clusters were analyzed for marker gene expression and cell identities were assigned corresponding to Caudal neural progenitors, Neural tube progenitors, and somite populations. Differential gene expression analysis was performed using R studio. Briefly, gene expression of a given cell identity was compared against all remaining cells using *FindMarkers* with a Wilcoxon rank-sum test. Both positively and negatively associated genes were retained (*only.pos = FALSE*), with no minimum log-fold-change or expression-frequency thresholds (*logfc.threshold = 0; min.pct = 0*). Genes were ranked by adjusted P value and average log2 fold-change, with positive and negative values indicating enrichment and depletion, respectively. DE analysis for porcine TLSs is outlined in **Table S5**.

