## Supplementary Information for "Cross-species axial trunk organoids reveal non-cell-autonomous regulation of developmental timing"

*Correspondence:
Li-Fang (Jack) Chu, Ph.D.
HMRB 408, 3330 Hospital Dr NW
Calgary, AB T2N 4N1, Canada
Phone: (403) 210-7233
Email: lifangjack.chu@ucalgary.ca


#### Supplementary Information

**Supplementary Figure 1, related to Figure 1**

**Supplementary Figure 2, related to Figure 2**

**Supplementary Figure 3, related to Figure 3**

**Supplementary Figure 4, related to Figure 4**

**Supplementary Figure 5, related to Figure 5**

**Supplementary Figure 6, related to Figure 6**

**Supplementary Figure 7, related to Figure 7**

### SUPP. FIGURE 1

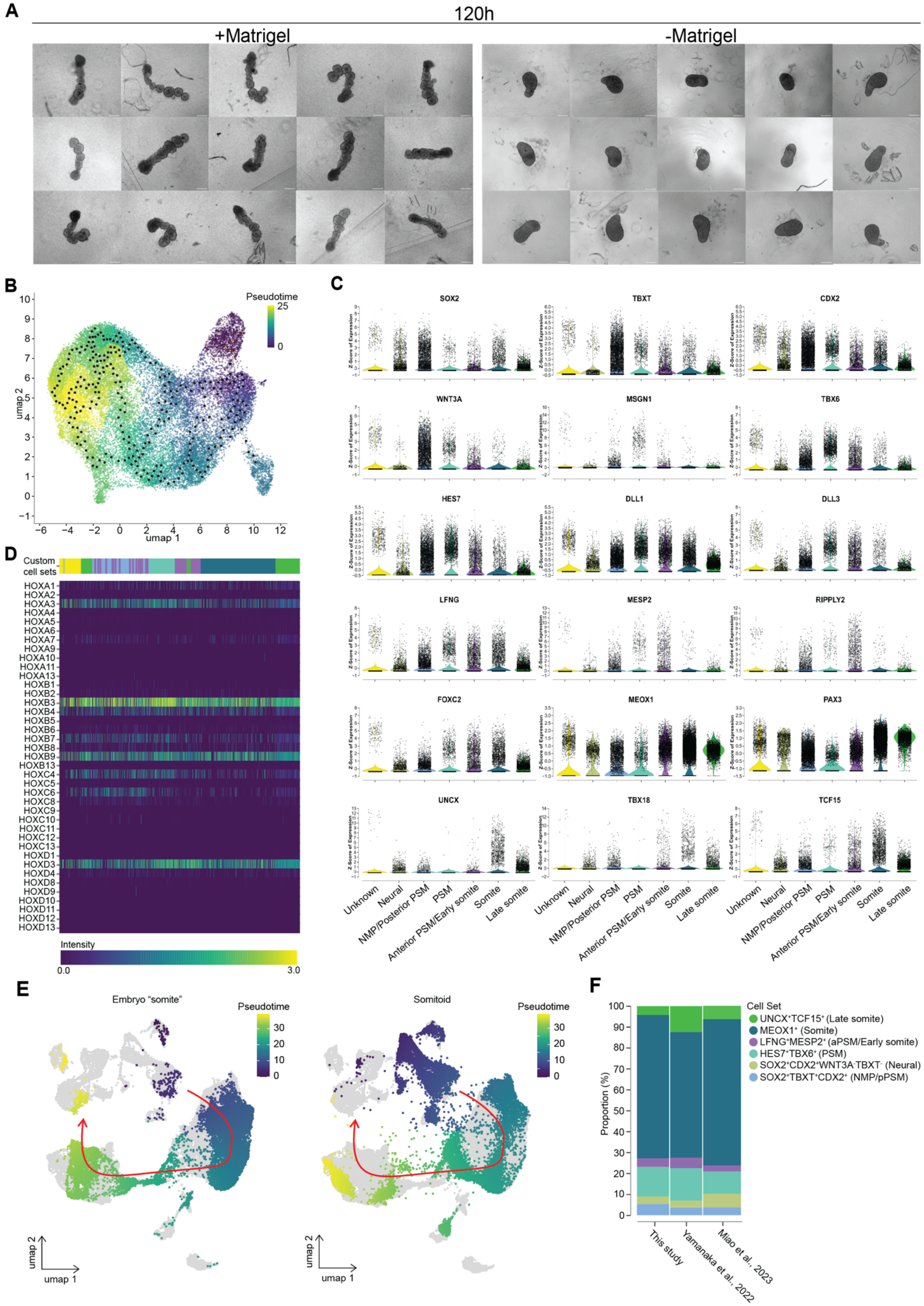

**Figure S1: Morphological and transcriptional robustness of hESC-derived somitoids.**

(A) Representative brightfield images showing reproducible somitoid morphology at 120h with or without Matrigel supplementation across independent experiments. Representative images compiled from >10 independent differentiations. Scale bars=200 µm

(B) Pseudotime analysis showing a continuous differentiation trajectory progressing from neuromesodermal progenitors (NMPs) through posterior and anterior presomitic mesoderm (PSM) toward somite and late somite cell states.

(C) Violin plots showing expression levels of representative markers across identified clusters.

(D) Heatmap showing expression of HOX genes across identified clusters.

(E) Comparison of pseudotime trajectories between CS12-16 human embryo trunk cells and somitoids on the integrated dataset.

(F) Comparison of cells expressing various somitogenesis markers between hESC somitoids and previously reported *in vitro* axioloids and segmentoids.

### Supp Figure 2

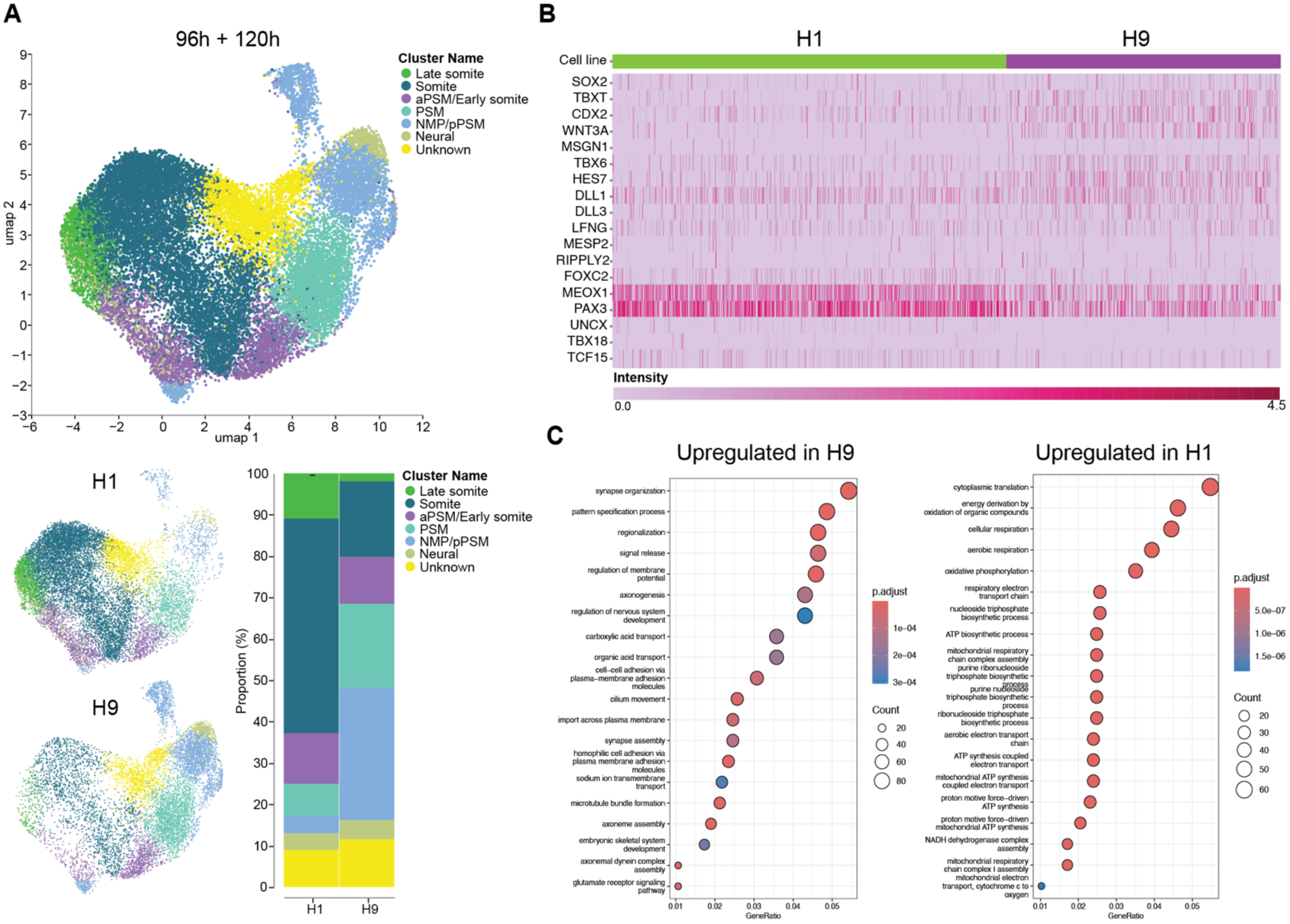



**Figure S2: scRNA-seq captures transcriptional differences between H1 and H9 somitoids.**

(A) UMAP visualization and proportion of cell clusters separated by cell line.

(B) Heatmap comparing expression of canonical somitogenesis and gastrulation genes between H1 and H9 somitoids.

(C) Gene ontology (GO) enrichment analysis of genes differentially expressed between H1 and H9 somitoids.

### SUPP. FIGURE 3

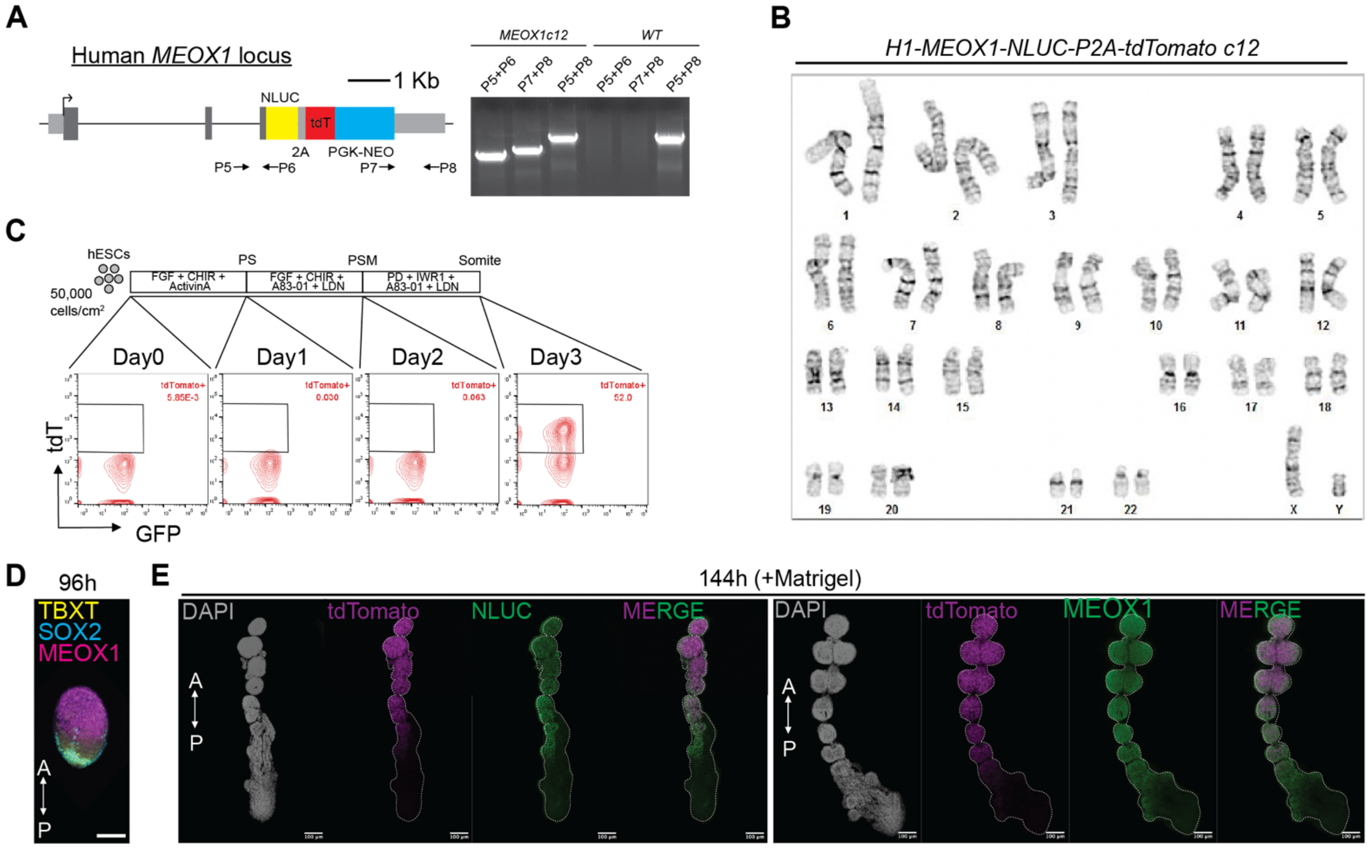


**Figure S3: An H1-MEOX1 reporter cell line captures real-time somite fate commitment**

(A) Targeting strategy for insertion of an *NLUC-P2A-tdTomato* reporter cassette into the endogenous *MEOX1* locus in H1 hESCs using CRISPR-Cas9. PCR genotyping of the correctly targeted clone (clone 12) confirmed integration of the reporter cassette compared with the parental H1 wild-type control.

(B) Karyotype analysis of the H1-*MEOX1-NLUC-P2A-tdTomato c12* line.

(C) Validation of the *MEOX1* reporter during directed 2D somite differentiation. Data shown is representative of at least three independent differentiations.

(D) Immunofluorescence of a 96h somitoid shows anterior MEOX1 expression and a posterior $TBXT^+SOX2^+$ neuromesodermal progenitor domain. Image shown is representative of >10 somitoids pooled from at least three independent differentiations.

(E) Immunofluorescence analysis of 144h somitoids (+Matrigel) generated using H1-*MEOX1-NLUC-P2A-tdTomato c12* showing co-localization of tdTomato, endogenous MEOX1, and NLUC. Image shown is representative of >10 somitoids.

Scale bars = 100 µm unless otherwise indicated.

### SUPP. FIGURE 4

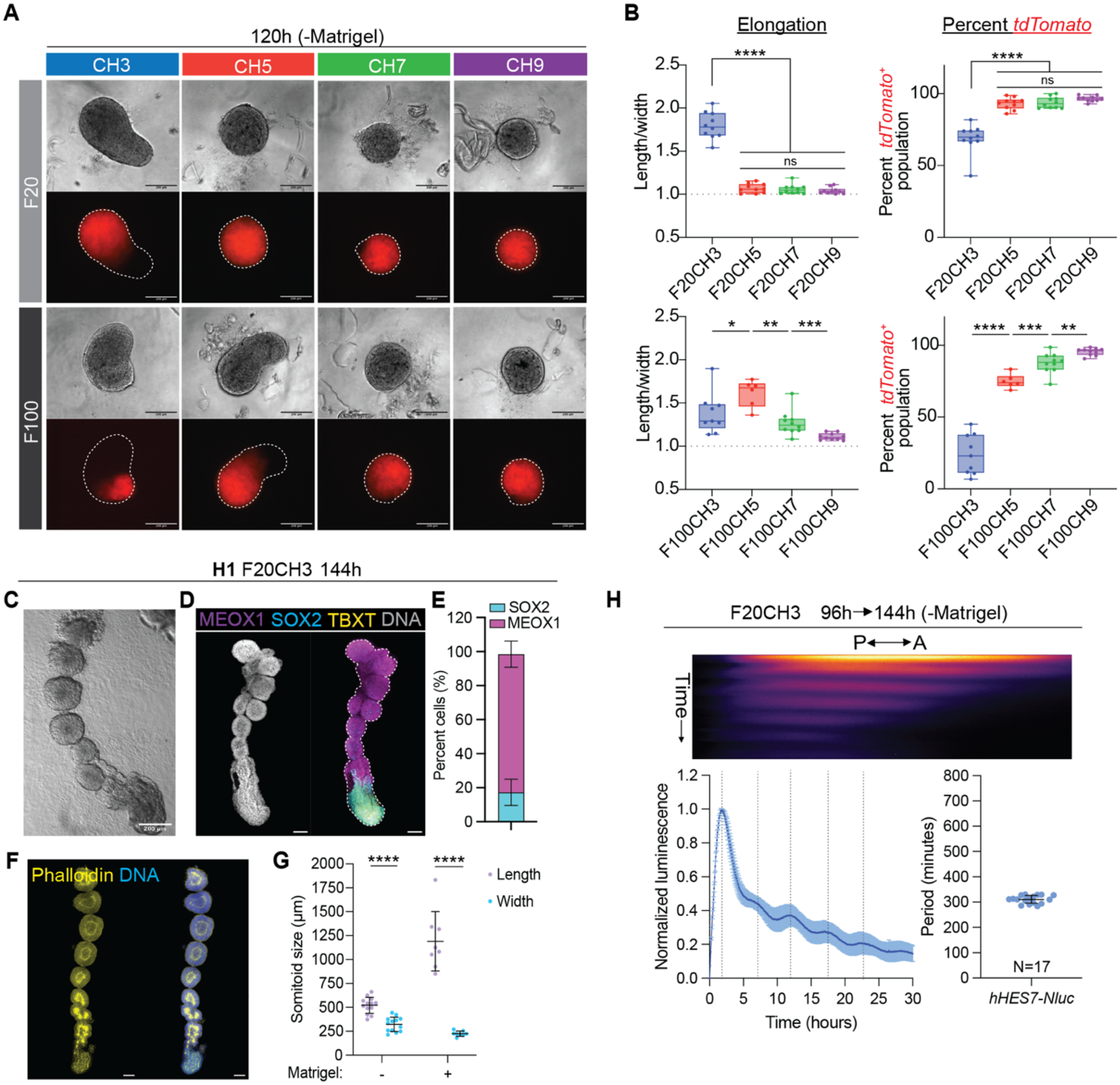

**Figure S4: A precise balance of FGF and WNT signaling pathways is necessary to permit proper somitogenesis.**

(A) Representative Brightfield and MEOX1-tdTomato reporter images of 120h somitoids cultured without Matrigel under different combinations of FGF2 (20 ng/mL or 100 ng/mL) and CHIR99021 (3, 5, 7, or 9 µM). Images shown are representative of >10 organoids from at least three independent differentiations.

(B) Quantification of axial elongation (length/width ratio) and percent MEOX1-$tdTomato^+$ area in 120h somitoids shown in (A). Each dot represents an individual somitoid: F20CH3, N=10; F20CH5, N=10; F20CH7, N=10; F20CH9, N=10; F100CH3, N=9; F100CH5, N=6; F100CH7, N=10; F100CH9, N=10. Data points are pooled from at least three independent experiments. Statistical analysis performed using Welch’s unpaired t-test (ns, not significant; **$p < 0.01$; ***$p<0.001$; ****$p < 0.0001$).

(C) Brightfield image of a representative F20CH3 somitoid at 144h. Images shown are representative of >10 organoids from at least three independent differentiations.

(D) Immunofluorescence showing A-P patterning in F20CH3 somitoids. Images shown are representative of >10 organoids from at least three independent differentiations.

(E) Quantification of $SOX2^+$ and $MEOX1^+$ areas in F20CH3 somitoids (N=7). Data shown is mean $\pm$ sd.

(F) Phalloidin staining of F20CH3 somitoids reveals epithelialized somite-like structures. Images shown are representative of >10 organoids from at least three independent differentiations.

(G) Morphometric analysis of F20CH3 somitoids demonstrating pronounced axial elongation with or without Matrigel embedding. Each dot represents an individual somitoid: -Matrigel, N=13; +Matrigel, N=8. Data shown is mean $\pm$ sd. Data compiled from at least three independent differentiations. Statistical analysis performed using ratio paired t test (****$p < 0.0001$).

(H) Segmentation clock dynamics in F20CH3 somitoids monitored using the H1-HES7-NLUC reporter between 96-144h. Each dot represents an individual somitoid. Data compiled from N=17 somitoids compiled from at least three independent differentiations.

Scale bars = 100 µm unless otherwise indicated.

### SUPP. FIGURE 5

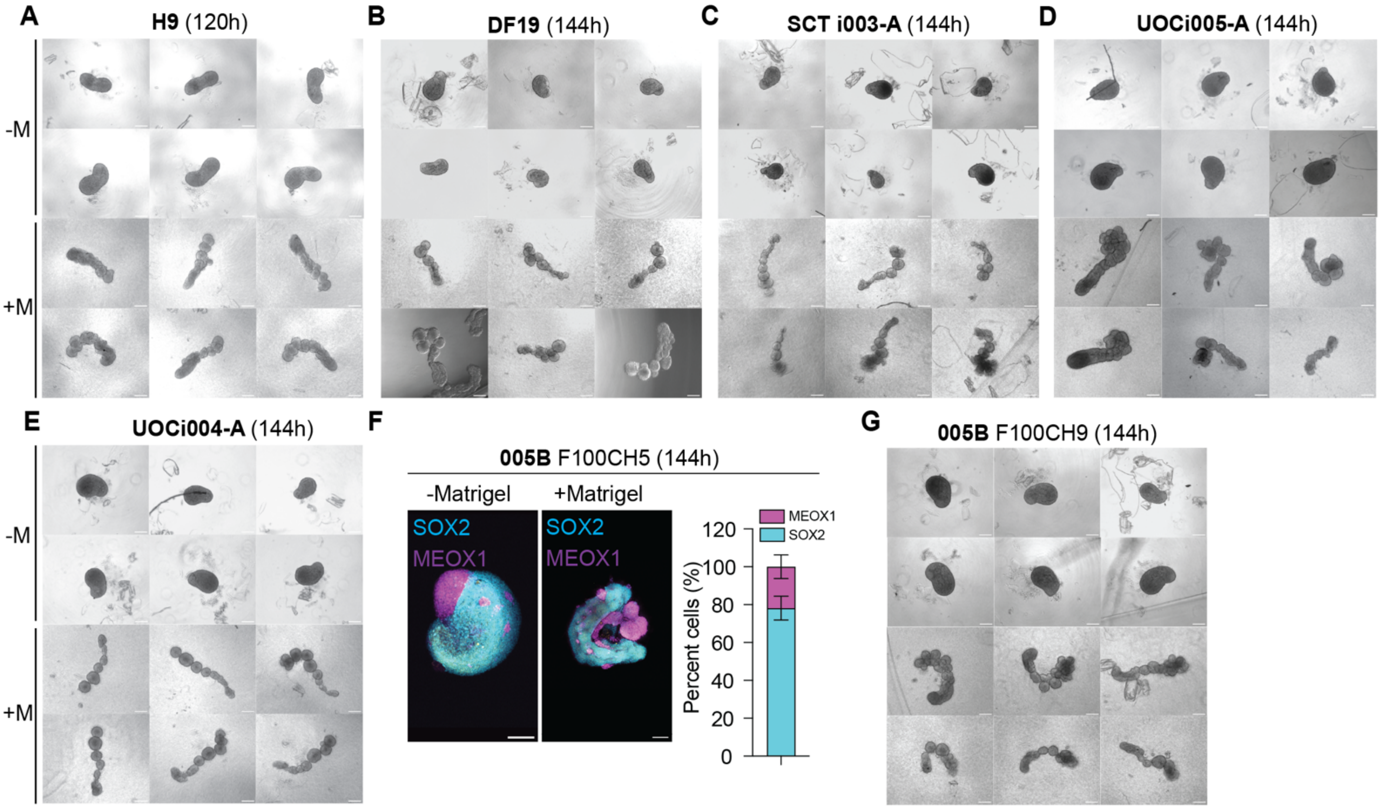



**Figure S5: Reproducible generation of somitoids across independent hPSC lines.**

**(A–E)** Representative brightfield images of somitoids generated using the F100CH5 signaling condition across multiple hPSC lines, including H9 (A), DF19 (B), SCTi003-A (C), UOCi005-A (D), and UOCi004-A (E). Images shown are representative of >10 somitoids from at least three independent differentiations.

**(F)** Analysis of 005B somitoids cultured under the F100CH5 condition showing abnormal morphology and lack of axial elongation. Immunofluorescence analysis reveals a predominance of $SOX2^+$ progenitor cells and reduced $MEOX1^+$ somite cells, indicating impaired somite fate specification under this signaling condition. Data shown is mean $\pm$ sd. Data pooled from -Matrigel and +Matrigel somitoids. N=9 from two independent differentiations.

**(G)** Optimization of signaling conditions for 005B somitoids. Increasing CHIR99021 to 9 µM in combination with F100 (F100CH9) restores proper somitoid morphology and enables the formation of elongated structures with segmented somite-like structures. Images shown are representative of >10 somitoids from at least three independent differentiations.

### SUPP. FIGURE 6

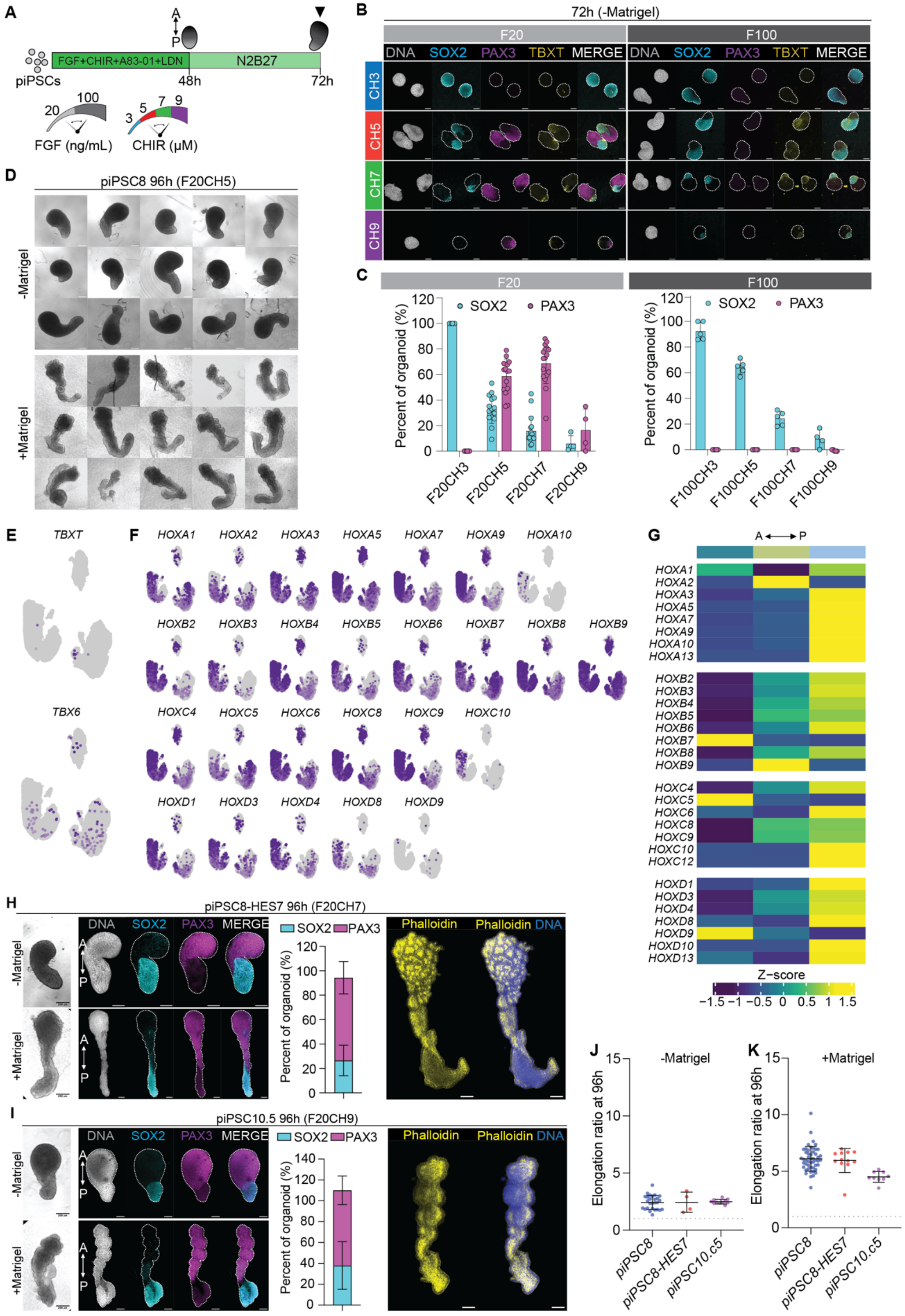

**Figure S6: Species-specific optimization of the FGF-WNT signaling balance enables generation of porcine TLSs.**

(A) Schematic illustrating the combinatorial screen of FGF2 and CHIR99021 concentrations used to identify signaling conditions supporting porcine TLS differentiation.

(B) Immunofluorescence analysis of 72h porcine aggregates cultured under the various FGF2-WNT signaling conditions. Images are representative of at least 3 TLSs per condition.

(C) Quantification of $SOX2^+$ and $PAX3^+$ regions in porcine aggregates at 72h across the various FGF2-WNT signaling conditions. Data shown is mean $\pm$ sd. Each dot represents an individual TLS. F20CH3, N=6; F20CH5, N=15; F20CH7, N=17; F20CH9, N=4; F100CH3, N=5; F100CH5, N=5; F100CH7, N=5; F100CH9, N=4.

(D) Representative brightfield images of 96h porcine TLSs cultured using the piPSC8 line under the optimized F20CH5 condition with or without Matrigel. Representative images compiled from >10 independent differentiations.

(E) Feature plots of canonical mesoderm-associated markers (*TBXT* and *TBX6*) showing little-to-no enrichment of these genes in a specific cluster.

(F) Feature plots of the HOX code expression in porcine TLSs.

(G) Expression heatmap of the HOX code genes across the various cell types of porcine TLSs.

(H) Brightfield image of a representative porcine TLS generated using the piPSC8-*HES7*c24.2 line at 96h. Images shown are representative of >10 organoids from at least three independent differentiations. Immunofluorescence shows A-P patterning in piPSC8-*HES7*c24.2 TLSs, with or without Matrigel. Quantification of $SOX2^+$ and $PAX3^+$ areas. Data shown is mean $\pm$ sd. Data pooled from -Matrigel and +Matrigel TLSs (N=9). Phalloidin staining reveals epithelialized tissue with apical actin organization. Images shown are representative of >10 organoids from at least three independent differentiations.

(I) Brightfield image of a representative porcine TLS generated using the piPSC10.5 line at 96h. Images shown are representative of >10 organoids from at least three independent differentiations. Immunofluorescence shows A-P patterning in piPSC10.5 TLSs, with or without Matrigel. Quantification of $SOX2^+$ and $PAX3^+$ areas. Data shown is mean $\pm$ sd. Data pooled from -Matrigel and +Matrigel TLSs (N=26). Phalloidin staining reveals epithelialized tissue with apical actin organization. Images shown are representative of >10 organoids from at least three independent differentiations.

(J) (K) Morphometric analysis of porcine TLSs generated from three independent lines demonstrating pronounced axial elongation without (J) or with (K) Matrigel embedding. Data shown is mean $\pm$ sd. Each dot represents an individual somitoid: -Matrigel: piPSC8, N=27; piPSC8-*HES7*c24.2, N=4; piPSC10.5, N=11. +Matrigel: piPSC8, N=49; piPSC8-HES7c24.2, N=12; piPSC10.5, N=9. Data pooled from at least three independent differentiations.

Scale bars = 100 µm unless otherwise indicated.

### SUPP. FIGURE 7

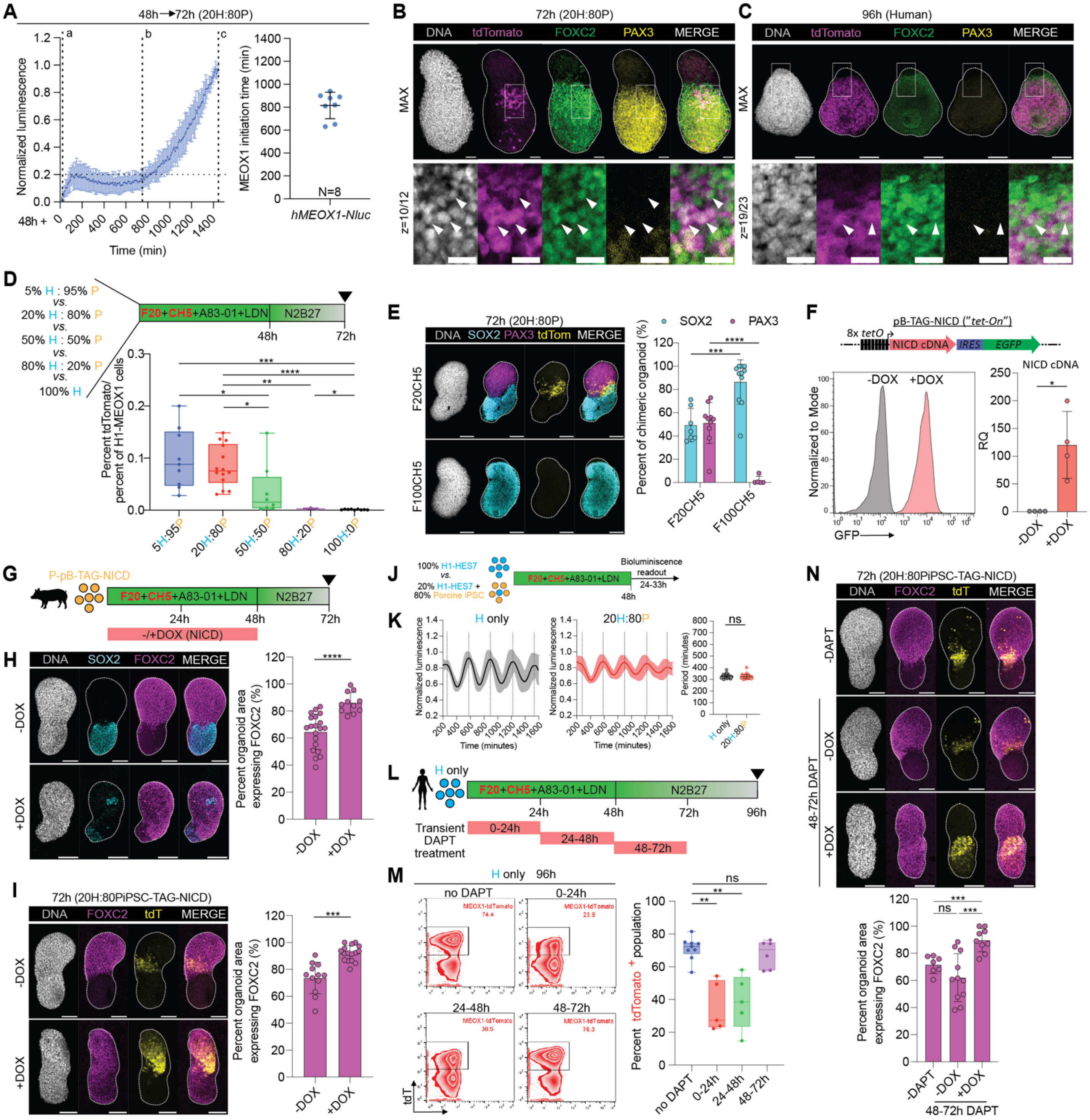

**Figure S7: Chimeric trunk organoids reveal non-cell autonomous regulation of species-specific somitogenesis tempo.**

(A) Live-cell bioluminescence imaging of 20H:80P chimeric organoids between 48-72 h post-aggregation using the H1-MEOX1-NLUC reporter. Representative bioluminescence trace (left) and quantification of the timing of MEOX1-NLUC initiation across independent experiments (right). Data shown is mean $\pm$ sd. Each dot represents an individual organoid. N=8 pooled from at least three independent differentiations.

(B) Immunofluorescence analysis of 72h 20H:80P chimeric organoids showing co-expression of MEOX1-tdTomato with the early somite marker FOXC2 (arrowheads), while remaining negative for a late somite marker PAX3. Images are representative of >5 organoids. Scale bars = 50 µm in the insets.

(C) Immunofluorescence analysis of 96h human-only somitoids showing a comparable $FOXC2^{+}PAX3^{-}$ $MEOX1\text{-}tdTomato^{+}$ population (arrowheads). Images are representative of >5 organoids. Scale bars = 50 µm in the insets.

(D) Human and porcine PSCs mixed at increasing human:porcine ratios on Day 0. Accelerated $MEOX1\text{-}tdTomato^{+}$ human cells at 72h show a dose-dependent increase with increasing proportions of surrounding porcine cells. Each dot represents a pool of six individual organoids from an independent differentiation. Data pooled from at least three independent differentiations. 5H:95P, N=9; 20H:80P, N=14; 50H:50P, N=8; 80H:20P, N=3; 100H:0P, N=9.

(E) Representative immunofluorescence images (left) of 72h 20H:80P chimeric organoids cultured under either F20CH5 (human and porcine-permissive) or F100CH5 (only human-permissive) conditions. Quantification of $SOX2^{+}$ and $PAX3^{+}$ areas in 72h chimeric organoids (right) cultured under either the F20CH5 (N=7) or F100CH5 (N=11) conditions. Data shown is mean $\pm$ sd. Each dot represents an individual organoid. Data pooled from at least three independent differentiations. Statistical analysis performed using Welch’s unpaired t-test (***$p<0.001$; ****$p < 0.0001$).

(F) Schematic representation of the pB-TAG-hNICD overexpression construct. The construct contains EGFP expressed under the DOX-inducible promoter that enables selection of clonal populations. The addition of DOX in the piPSC8-pB-TAG-NICD line results in a ~100-fold homogeneous activation of GFP (left) and a concomitant ~100-fold upregulation of NICD transcript abundance as measured by qPCR (right). Data shown is mean $\pm$ sd. Each dot is a pool of 3 organoids obtained from an independent differentiation. N=4. Statistical analysis performed using a ratio paired t test (*$p < 0.05$).

(G) Experimental schematic illustrating transient DOX treatment between 0-48h to TLSs generated from the piPSC8-pB-TAG-NICD line to assay for their fate distribution at 72h post-aggregation.

(H) Representative immunofluorescence images (left) of 72h porcine TLSs generated using the piPSC8-pB-TAG-NICD line cultured without (-DOX) or with (+DOX) treatment. Quantification of $FOXC2^{+}$ fate proportion in 72h porcine TLSs (right) cultured without DOX (-DOX, N=20) or 0-48h DOX (+DOX, N=11). Data shown is mean $\pm$ sd. Each dot represents an individual organoid. Data pooled from at least three independent differentiations. Statistical analysis performed using a ratio paired t test (****$p < 0.0001$).

(I) Representative immunofluorescence images (left) of 72h 20H:80P chimeric organoids generated using the piPSC8-pB-TAG-NICD line cultured without (-DOX) or with (+DOX) treatment. Quantification of $FOXC2^{+}$ area in 72h chimeric organoids (right) cultured without DOX (-DOX, N=12) or 0-48h DOX (+DOX, N=16). Data shown is mean $\pm$ sd. Each dot represents an individual organoid. Data pooled from at least three independent differentiations. Statistical analysis performed using a ratio paired t test (***$p < 0.001$).

(J) Experimental schematic illustrating bioluminescence imaging of the human *HES7* reporter cell line in human-only somitoids *vs.* 20H:80P chimeric organoids cultured under the F20CH5 condition. Both organoids were cultured until 48h followed by bioluminescence imaging over 24-33 hours.

(K) Representative oscillation traces of H1-*HES7* reporter line in human-only somitoids and 20H:80P chimeric organoids cultured using the F20CH5 condition (left). Dark lines indicate a mean of 12 individual organoids and the shaded region represents the variation across the organoids. Data shown is representative of three independent differentiations. Quantification of peak-to-peak periodicity (right) between the human-only (N=36) and chimeric organoids (N=36). Data shown is mean $\pm$ sd. Each dot represents an individual organoid. Data pooled from three independent differentiations. Statistical analysis performed using Welch’s unpaired t-test (ns, not significant).

(L) Experimental schematic illustrating transient inhibition of NOTCH signaling in human somitoids using the γ-secretase inhibitor DAPT for 24h during successive stages of differentiation (0-24h, 24-48h, or 48-72h).

(M) Representative flow cytometry analysis of *MEOX1-tdTomato* expression in untreated and transiently DAPT-treated human-only somitoids at 96h post-aggregation (left). Data shown is representative of at least five independent differentiations. Quantification of $MEOX1\text{-}tdTomato^{+}$ human cells following transient DAPT treatment (right). Each dot represents a pool of 4-6 individual organoids pooled from an independent differentiation. -DAPT, N=9; 0-24h, N=5; 24-48h, N=5; 48-72h, N=6. Statistical analysis performed using Welch’s unpaired t-test (ns, not significant; **$p < 0.01$).

(N) Representative immunofluorescence images of 72h 20H:80P chimeric organoids generated using the piPSC8-pB-TAG-NICD line cultured without 48-72h DAPT treatment (-DAPT), or with DAPT treatment in the absence (-DOX) or presence (+DOX) of DOX. Quantification of $FOXC2^{+}$ area in 72h chimeric organoids with -DAPT (N=7) *vs.* +DAPT-DOX (N=11) *vs.* +DAPT+DOX (N=9). Each dot represents an individual organoid. Data shown is mean $\pm$ sd. Data pooled from at least three independent differentiations. Statistical analysis performed using a ratio paired t test (ns, not significant; ***$p < 0.001$).

Scale bars = 100 µm unless otherwise indicated.
